# A mechanistic model for neuronal regulation of arteriolar blood flow in the mouse brain

**DOI:** 10.64898/2026.12.07.771951

**Authors:** Guanhua Sun, Charles S. Peskin

## Abstract

Functional hyperemia matches local blood flow to neuronal demand, yet the transformation from neuronal activity to hemodynamic changes, which spans multiple processes with different timescales, remains to be elucidated. We introduce an ordinary differential equation model that couples neuronal dynamics, neurovascular signaling, and arteriolar wall mechanics. The calibrated model translates whisker stimulation into a quantitative prediction of arteriolar dilation, capturing the measured response amplitude, delayed peak, and recovery after stimulation. Systematic stimulus sweeps show that neuronal adaptation selects which temporal patterns most effectively recruit the vascular response: an intermediate-frequency band maximizes dilation, whereas prolonged stimulation increasingly affects response duration and cumulative flow rather than peak radius. Passive-wall stiffness and nitric-oxide sensitivity instead control vascular gain and can compensate to produce the same peak dilation without materially shifting the preferred stimulus frequency. Driving the model instead with recorded neural activity from the visual cortex, we predict slow, phase-ordered hemodynamic changes arising from irregular neuronal fluctuations. Together, these results distinguish different mechanisms within functional hyperemia and thus provide a framework for making experimentally testable links among different processes.

## 1 Introduction

Lacking sufficient intrinsic energy reserves, the mammalian brain requires continuous delivery of oxygen and metabolic substrates to sustain neural function. Moment-to-moment changes in neuronal activity must therefore be rapidly translated into local changes in blood flow through neurovascular coupling to replenish the tissue ^1–4^. Neurovascular coupling contributes to the blood-oxygen-level-dependent (BOLD) signal measured with functional magnetic resonance imaging (fMRI). Changes in local blood flow and oxygen consumption alter the concentration of deoxyhemoglobin, which gives rise to the contrast used to map brain activity. Interpreting this signal therefore requires understanding how neuronal activity recruits a vascular response and how the resulting oxygen delivery compares with metabolic demand ^4–6^. Impaired neurovascular coupling in hypertension and Alzheimer’s disease further underscores the physiological importance of this relationship ^2,7^. A quantitative understanding of how neuronal activity, vasoactive signaling, and vascular mechanics interact is therefore important for explaining both normal functional hyperemia and its disruption in disease.

Modeling functional hyperemia is challenging because the vascular response emerges from interactions among neurons, astrocytes, endothelial cells, smooth muscle cells, and pericytes across different vascular segments^2,5^. Neuronal activity, biochemical signaling, oxygen transport, and vessel-wall motion operate on different spatial and temporal scales, making their contributions difficult to resolve simultaneously in vivo ^3^. Hemodynamic measurements further combine these effects: the BOLD signal depends on changes in blood flow, blood volume, and oxygen consumption, so its amplitude and timing cannot be interpreted as a direct measure of neuronal activity ^5^. The modeling challenge is therefore to capture the interactions that shape the vascular response while keeping their individual contributions interpretable.

Recent mouse barrel-cortex experiments provide a concrete target for mechanistic modeling. During whisker stimulation, penetrating arterioles dilate with a stereotyped time course that may include a brief sub-baseline radius change before the delayed peak dilation ^8^. Related experiments in rodent barrel and sensory cortex show that the relationship between stimulus-evoked neuronal activity and cerebral blood flow (CBF) is nonlinear and depends on stimulus frequency and duration ^9–12^. Cerebellar experiments further suggest that frequency-dependent vascular responses can reflect competition between vasodilatory and vasoconstrictive mechanisms ^13^. Together, these observations suggest that the vascular response is not simply a copy of the neuronal activity. Instead, the stimulus-to-vascular transformation is shaped by the interaction of neural activity, vasoactive signaling, and vessel-wall mechanics.

Existing mathematical models have addressed important parts of this problem. Balloon-Windkessel models reproduce BOLD, blood-flow, and blood-volume dynamics, but they typically coarse-grain the local biochemical and mechanical processes ^5,6,14^. On the other hand, detailed neurovascular models resolve the detailed biochemical and endothelial pathways, but are often driven by artificially imposed calcium, shear, or pressure inputs rather than realistic neuronal activity ^15–20^. To clarify how neuronal stimulation produces changes in local blood flow, a model that couples neuronal dynamics, vasoactive signaling, and vascular mechanics within a single dynamical system is needed.

Here we develop a mechanistic dynamical model that links neuronal stimulation to arteriolar dilation through adaptive firing, calcium-dependent nitric oxide (NO) signaling, and vessel-wall mechanics. Neuronal activity drives both oxygen consumption and vasodilation, while the resulting blood flow replenishes tissue oxygen and feeds back onto NO production. This coupling allows us to examine how neuronal dynamics, vasoactive signaling, and vascular mechanics jointly shape the amplitude and timing of functional hyperemia.

Calibrated to published whisker-evoked arteriole measurements, the model captures the amplitude, delayed peak, and recovery of dilation. We then use stimulus sweeps and vascular perturbations to distinguish how neuronal adaptation selects effective stimulus timescales from how wall stiffness and NO sensitivity set response amplitude. Driving the downstream modules with recorded visual-cortex activity reveals how irregular firing is integrated into slower vascular and oxygen fluctuations. Together, these analyses connect distinct features of the vascular response to specific neuronal, biochemical, and mechanical processes, providing predictions that can be tested through targeted perturbations.

## 2 Results

### 2.1 A modular mean-field model of neuronal regulation of arteriolar blood flow

We aim to create a model that represents a local cortical neurovascular compartment in the mouse cortex: a local population of neurons regulates a representative arteriole that supplies the same tissue volume. Within this compartment, we decompose neuronal regulation of arteriolar blood flow into three coupled subprocesses (Fig. 1). The *neuronal process* describes how a connected neural population responds to external stimulation with spike-frequency adaptation. The *neurovascular process* translates neural firing into changes of calcium signal, calcium-dependent Nitric Oxide (NO) activation, and oxygen consumption. The *vascular-fluid process* describes how NO-dependent changes in active wall tension regulate arteriole radius and blood flow, thereby replenishing local tissue oxygen.

**Figure 1.**
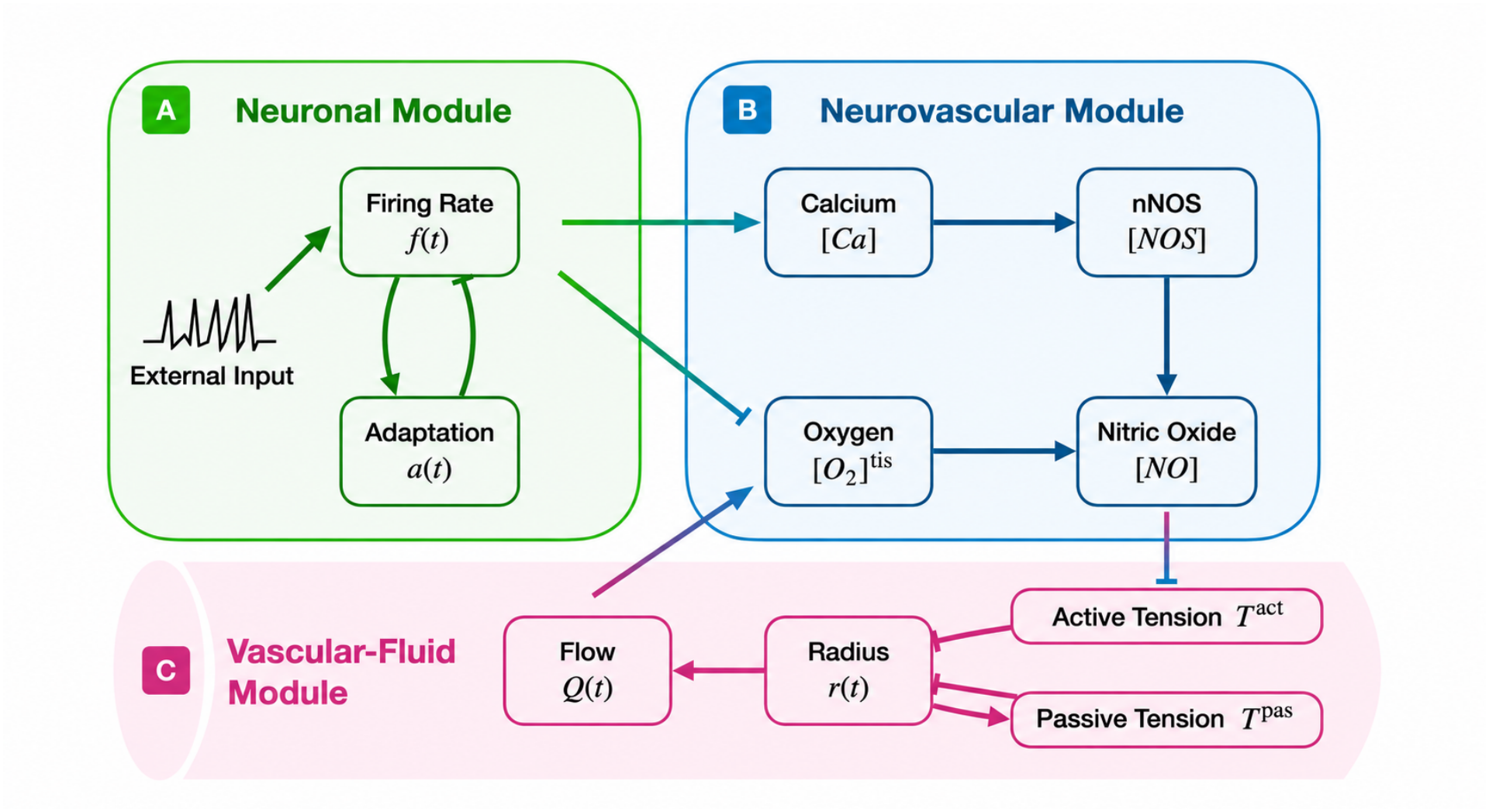
Three coupled modules of the model. **A**, The neuronal module converts external input into population firing rate *f* (*t*); adaptation *a*(*t*) provides negative feedback during sustained firing. **B**, The neurovascular module: neuronal firing will increase calcium concentration, consequently neuronal nitric oxide synthase (nNOS) and NO activity, but consumes tissue oxygen, which influences NO production. **C**, The vascular-fluid module converts NO-dependent active tension and stretch-dependent passive tension into arteriolar radius *r*(*t*) and volumetric flow *Q*(*t*). Flow closes the feedback loop by determining oxygen delivery. Arrowheads indicate positive effects (increases), whereas blunt-ended lines indicate negative effects (decreases) on the target variable.

In the mouse brain, sensory signals are relayed from subcortical structures, primarily the brainstem and thalamus, to cortical sensory areas, where they are further processed ^21^. To represent the mean-field activity of the modeled neural population, we use a firing-rate model with recurrent excitation and spike-frequency adaptation (Fig. 1A), following similar past works ^22,23^:

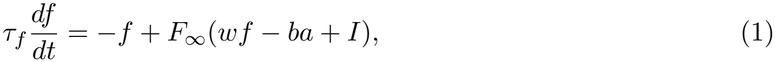

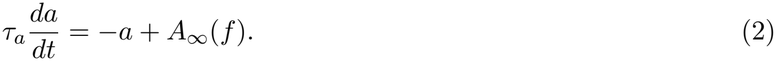

Here *f* denotes the population firing rate, expressed as the mean number of spikes per neuron per second, and *a* describes the strength of adaptation. The parameters *I, w*, and *b* specify the external drive, weight of recurrent excitation, and weight of adaptation feedback, respectively. *F*_∞_ and *A*_∞_ are sigmoidal activation functions defined in the *SI Appendix*. Repeated sensory stimulation commonly produces a strong onset response followed by progressively attenuated activity. To reproduce this temporal motif, we fitted the neuronal parameters to the frequency-dependent cortical response reported by Kheradpezhouh et al. ^24^ . In the absence of stimulation, the firing-rate system relaxes to a stable baseline (*f*_0_, *a*_0_); with pulses of stimuli, fast recurrent excitation generates a strong firing response at stimulus onset, whereas the slower adaptation variable builds across the pulse train and suppresses subsequent firing until it relaxes after stimulation ^24,25^. The fitting process and the fitted parameters are reported in the *SI Appendix*, and the fitted results are presented in Fig. S1.

For the neurovascular module, we model the well-established calcium-dependent nitric-oxide pathway involved in functional hyperemia ^1,2^. The following equations describe how neuronal firing changes calcium concentration, neuronal nitric oxide synthase (nNOS) activation, NO production, and local oxygen balance (Fig. 1B):

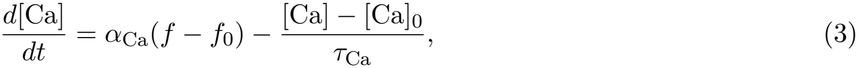

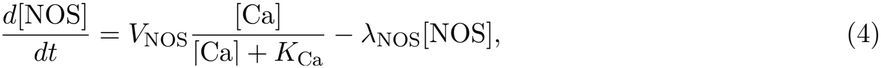

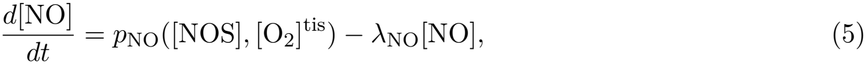

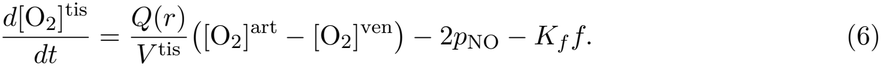

With

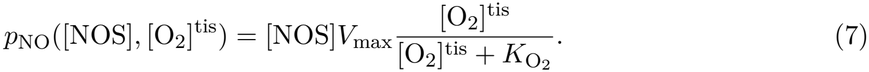

With a higher firing rate than the equilibrium, the neuronal calcium signal accumulates (Eq. 3), triggering the calcium-dependent NOS pathway (Eq. 4) and gradually building the NO signal (Eq. 5). NO production is activated by nNOS but also influenced by the tissue oxygen level (Eq. 7). Two coupled effects of neuronal firing meet in Eq. 6: firing activity and NO production consume tissue oxygen, whereas blood flow *Q*(*r*) replenishes it. Thus neuronal activity creates an immediate metabolic demand while simultaneously recruiting the slower hemodynamic response that compensates for it. We assume that arterial oxygen content [O_2_]^art^ is constant and obtain venous oxygen content [O_2_]^ven^ from tissue oxygen through the algebraic Hill relation:

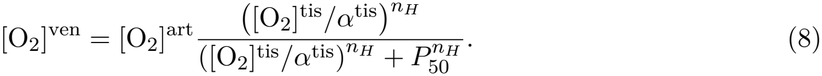

Here *α*^tis^ is the effective tissue oxygen solubility, *P*_50_ is the oxygen partial pressure at 50% hemoglobin saturation, and *n*_*H*_ is the dimensionless Hill coefficient describing cooperative oxygen binding. We assume that hemoglobin is fully saturated with oxygen in arterial blood and neglect dissolved oxygen in blood, so [O_2_]^art^ = 4[Hb], where [Hb] is the total molar concentration of hemoglobin tetramers per blood volume. The derivation, equilibration assumptions, and parameter values are given in Materials and Methods. We assume a well-mixed tissue compartment and do not consider spatial transport of NO or oxygen ^26,27^.

In the vascular-fluid module, we represent the local arteriole as a uniform cylindrical segment of fixed length *L*, with changes in vessel geometry described by a single variable, radius *r*(*t*). NO-dependent active tension and passive wall mechanics determine the radius, which in turn determines blood flow according to Poiseuille’s law:

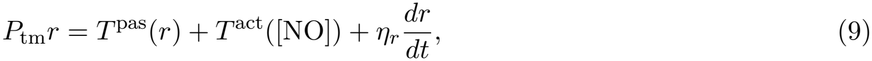

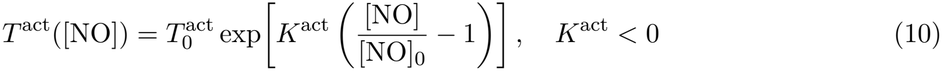

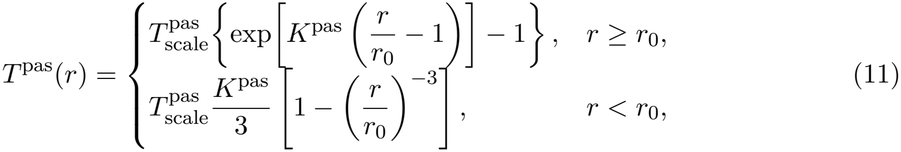

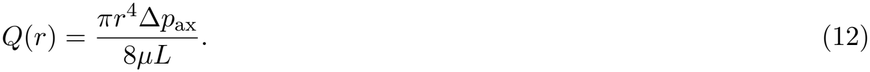

Here, 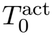 is active wall tension at the resting NO concentration, whereas 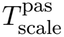 is a passive-tension prefactor. By Laplace’s law, the wall equation balances three forces at equilibrium: the transmural pressure *P*_tm_, treated as constant here, that distends the vessel, wall elasticity creates passive tension (*T* ^pas^) that resists stretch, and the NO-dependent active tension (*T* ^act^) supported by the smooth muscle. Any movement of the vessel is dissipated through the radial wall viscosity *η*_*r*_ and therefore changes the radius gradually rather than instantaneously (Eq. 9). Increasing NO reduces active tension exponentially and promotes dilation, with the response controlled by the negative dimensionless parameter *K*^act^ (Eq. 10). Passive tension (*T* ^pas^) also changes nonlinearly as the arteriole radius increases or decreases (Eq. 11). We assume Poiseuille flow through the modeled arteriolar segment, with fixed axial pressure drop Δ*p*_ax_, blood viscosity *µ*, and segment length *L*; consequently, blood flow varies only with the fourth power of the radius (Eq. 12). The model does not include myogenic or fluid-structure feedback.

Related neurovascular and vascular equations have been explored in more details in the past ^15,17,20^; here they are condensed into a seven-state system. Two features distinguish the present implementation. First, NO production is gated by tissue oxygen level (Eq. 7), so transient demand can modulate the dilatory drive. Second, wall mechanics feed back through the blood flow that changes the arterio-venous oxygen concentrations. The complete euqations, steady-state constraints, and fitted parameters are given in *SI Appendix*.

### 2.2 The fitted model predicts cortical arteriolar dilation evoked by whisker stimulation

With neuronal module fitted, we then calibrated the rest of model parameters to normalized arteriole dilation recorded in mouse barrel cortex during the 4-Hz, 5-s whisker-stimulation protocol of Chow et al. ^8^ . The fitted trace follows the experimental data across the small initial constriction, broad dilation, and return toward baseline (Fig. 2A,B). This calibrated response provides a reference condition for examining how the internal model variables generate the response.

**Figure 2.**
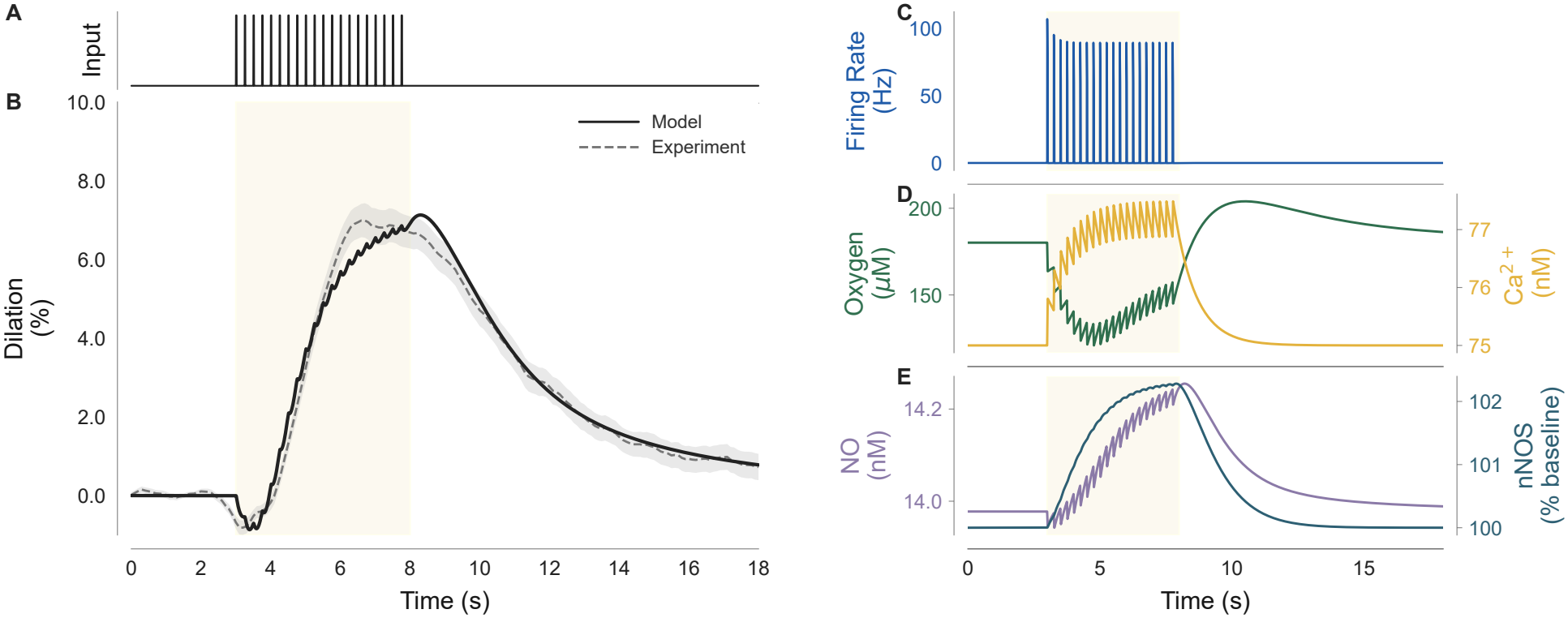
Calibration of the model to whisker-evoked arteriolar dilation. **A**, A train of 20-ms input pulses at 4 Hz was applied from 3 to 8 s. **B**, Simulated dilation (solid black) overlaid on the experimental mean from Chow et al. ^8^ (dashed gray; shaded band, SEM; whole-window RMSE = 0.0031). The calibrated trajectory includes a -0.87% initial constriction, approximately 7% peak dilation, and post-stimulus recovery. **C**, Modeled firing-rate response. **D**, Tissue oxygen (green, left axis) and calcium concentration (gold, right axis). **E**, NO concentration (purple, left axis) and effective nNOS activity normalized to baseline (teal, right axis). Pale shading marks stimulation.

Panels C-E show how the input pulse train generates the vascular response. Each 4-Hz input pulse (Fig. 2A) drives a brief increase in firing rate. The response is largest at the beginning of the train and then adapts to lower peaks (Fig. 2C). As firing increases modeled oxygen demand, tissue oxygen falls promptly, while calcium accumulates across successive pulses (Fig. 2D). Calcium-dependent NOS recruitment and oxygen feedback then shape the slower NO waveform; rising NO lowers active wall tension and produces the delayed dilation (Fig. 2E). The complete state decomposition is shown in Fig. S2.

Within the model, the initial constriction results from a short competition between these processes. Activity-dependent oxygen consumption rises almost immediately, whereas calcium-dependent nNOS and NO signaling take longer to build. During this gap, oxygen falls below its basal level, NO production is briefly reduced, and active tension increases before the dilatory pathway catches up (Fig. S2F–H). If we assume the oxygen is always abundant for NO production, then the vessel begins to dilate without first constricting (Fig. S3) - our model is able to achieve both phenomenologically. This comparison links the modeled dip to the transient oxygen depletion without claiming that it is the only biologically plausible explanation in vivo; alternative constrictive pathways are considered in the Discussion.

### 2.3 Adaptive neuronal dynamics shape vascular responses to stimulus duration and frequency

Having fitted the model at a single stimulus frequency and duration, we next varied the frequency and duration separately to determine how different stimuli shape the vascular response (Fig. 3). We first changed stimulus duration while holding frequency at 4 Hz. The traces overlap until the shorter trains end; the 1-s response begins to recover while longer responses continue to rise (Fig. 3A). Each additional second, however, contributes less to the peak. At 4 Hz, dilation reaches 95% of its extended-duration maximum by 4.5 s. During a 7-s train, it remains near this plateau until stimulation ends and then returns toward baseline. The same rise-and-plateau relationship appears at the other tested frequencies, although each approaches a different response level (Fig. 3B).

**Figure 3.**
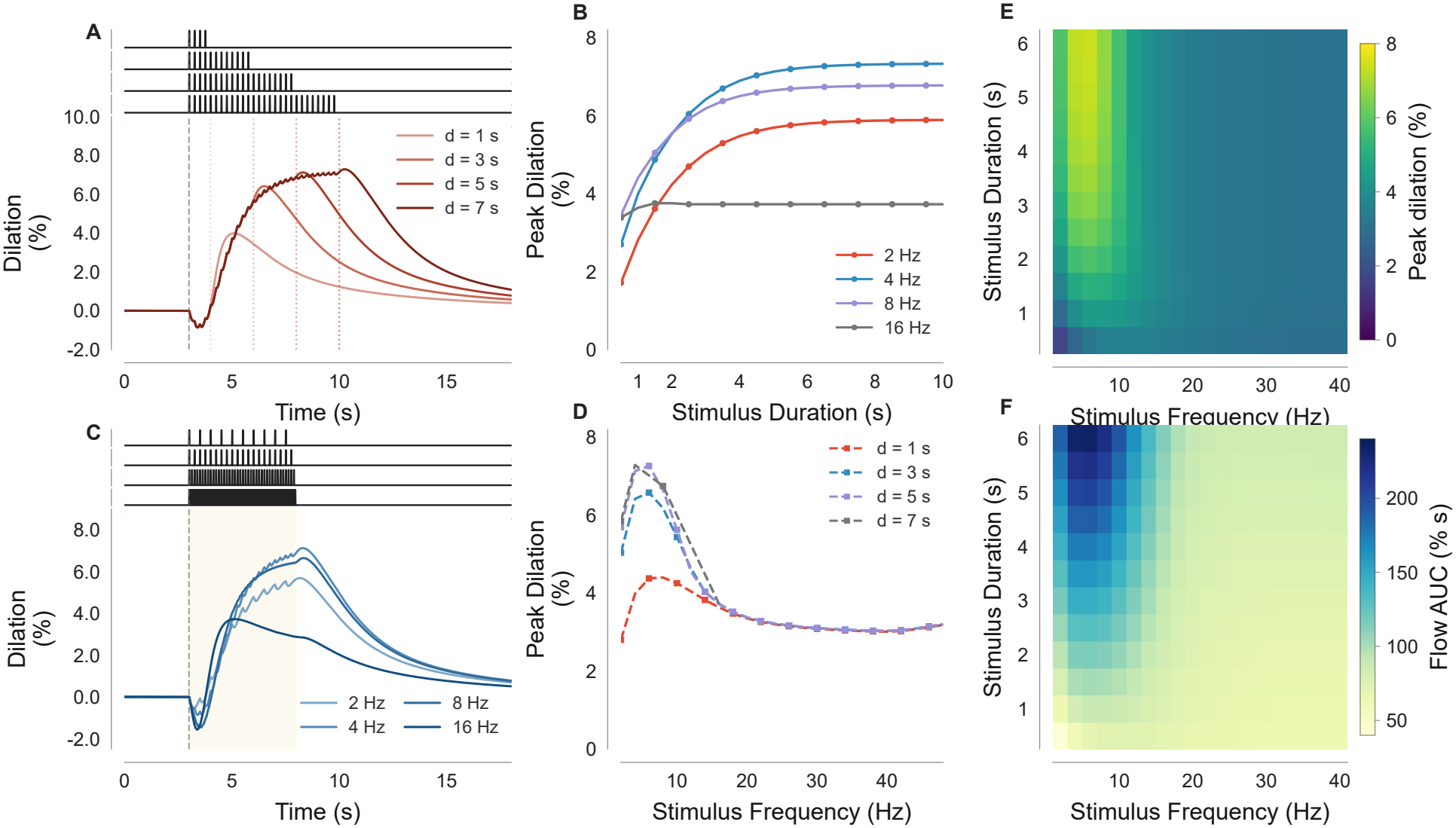
Stimulus frequency and duration jointly determine dilation and blood flow. **A**, Modeled dilation during 4-Hz trains lasting 1, 3, 5, or 7 s; input rasters appear above the traces, the gray dashed line marks onset, and color-matched dotted lines mark offset. **B**, Peak dilation versus duration for 2, 4, 8, and 16 Hz; these curves extend in 0.5-s increments through 10 s. **C**, Dilation during 5-s trains at 2, 4, 8, and 16 Hz, with corresponding input rasters. **D**, Peak dilation versus frequency for 1-, 3-, 5-, and 7-s trains on the 2–48-Hz grid. **E**, Peak dilation across the complete 0.5–6-s frequency–duration grid. **F**, Relative excess-flow during the 18 s simulation window over the same grid.

The internal trajectories explain why increasing duration eventually stops increasing the peak. Shortly after the stimuli, the firing-rate response adapts toward a new equilibrium; calcium and effective NOS then approach their own stimulus-dependent levels (Fig. S4), which further induces a new equilibrium for the active tension that keeps the arteriole dilated. Once the dilating drive and wall forces are close to balance, later pulses mainly maintain the dilation rather than increase it further.

Changing frequency at fixed duration produces a different, non-monotonic pattern. As frequency increases from 2 to 16 Hz, peak dilation first rises and then falls, with the largest response near 5 Hz (Fig. 3C,D). The initial constriction changes much less than the later dilation, indicating that the onset imbalance is relatively robust to the pulse pattern. At low frequency, widely spaced pulses do not build a large sustained signal. By analyzing two representative cases at 5 Hz and 16 Hz (Fig. S5), we found that the higher-frequency train produces stronger neuronal adaptation, which reduces mean firing and the downstream calcium, NOS, and NO signals. This intermediate-frequency preference is already constrained by the independent neuronal fit; the coupled model shows how it is transmitted to the vascular response. The response has a broad maximum near 5–6 Hz and is attenuated at higher frequencies. Oxygen remains higher during the 16-Hz train than during the 5-Hz train, showing that the weaker high-frequency response is not caused by oxygen exhaustion (Fig. S5C). Similar nonlinear frequency dependence has been reported in cortical and cerebellar preparations, although the preferred frequency varies across experimental settings ^9–11,13^. Because each modeled stimulus pulse lasts 20 ms, we limited the sweep to 48 Hz to prevent pulses from overlapping. This upper bound belongs to the stimulation protocol rather than to the model dynamics.

The full maps bring these two effects together. Peak dilation forms a band of strong responses near 5–6 Hz and changes little once a train is long enough for the response to approach its plateau (Fig. 3E). We can also calculate the total cumulative excess flow over the simulated time course, which continues to grow with stimulus duration because longer stimulation keeps the vessel dilated for more time (Fig. 3F). Peak dilation and total delivered flow therefore describe different consequences of the same stimulus: frequency determines which pulse patterns are transmitted most effectively, whereas duration strongly affects how long the elevated flow is maintained. Neither frequency nor pulse count alone defines stimulus strength.

### 2.4 Wall stiffness and NO sensitivity change response size but preserve frequency dependence

The preceding frequency and duration sweeps hold the mechanical properties of the arteriolar wall fixed. In different pathological conditions such as hypertension and aging, vascular remodeling can change both passive stiffness and responsiveness to vasoactive signals ^7,28,29^, and the same upstream neural activity may produce different amounts of functional hyperemia. To separate changes in downstream vascular gain from changes in neuronal stimuli, we varied two effective parameters: *K*^pas^, which controls how strongly the passive wall resists stretch, and *K*^act^, which controls how strongly the vessel relaxes in response to NO, while fixing other parameters.

We first tested each altered vessel with the 4-Hz, 5-s control protocol. Lower *K*^pas^ allows a larger dilation, whereas higher *K*^pas^ limits the response (Fig. 4A). On the other hand, stronger NO sensitivity increases dilation, while weaker sensitivity reduces it (Fig. 4B). When the two parameters are varied together, one change can offset the other, producing an iso-response contour along which peak dilation remains close to control (Fig. 4C). Peak amplitude alone therefore cannot identify whether passive wall resistance or NO sensitivity has changed. Gray cells mark combinations outside the model’s mechanically stable regime: the wall force balance no longer provides a restoring response, and the simulated radius collapses or expands without bound. We exclude these combinations rather than interpret them as physiologically realistic.

**Figure 4.**
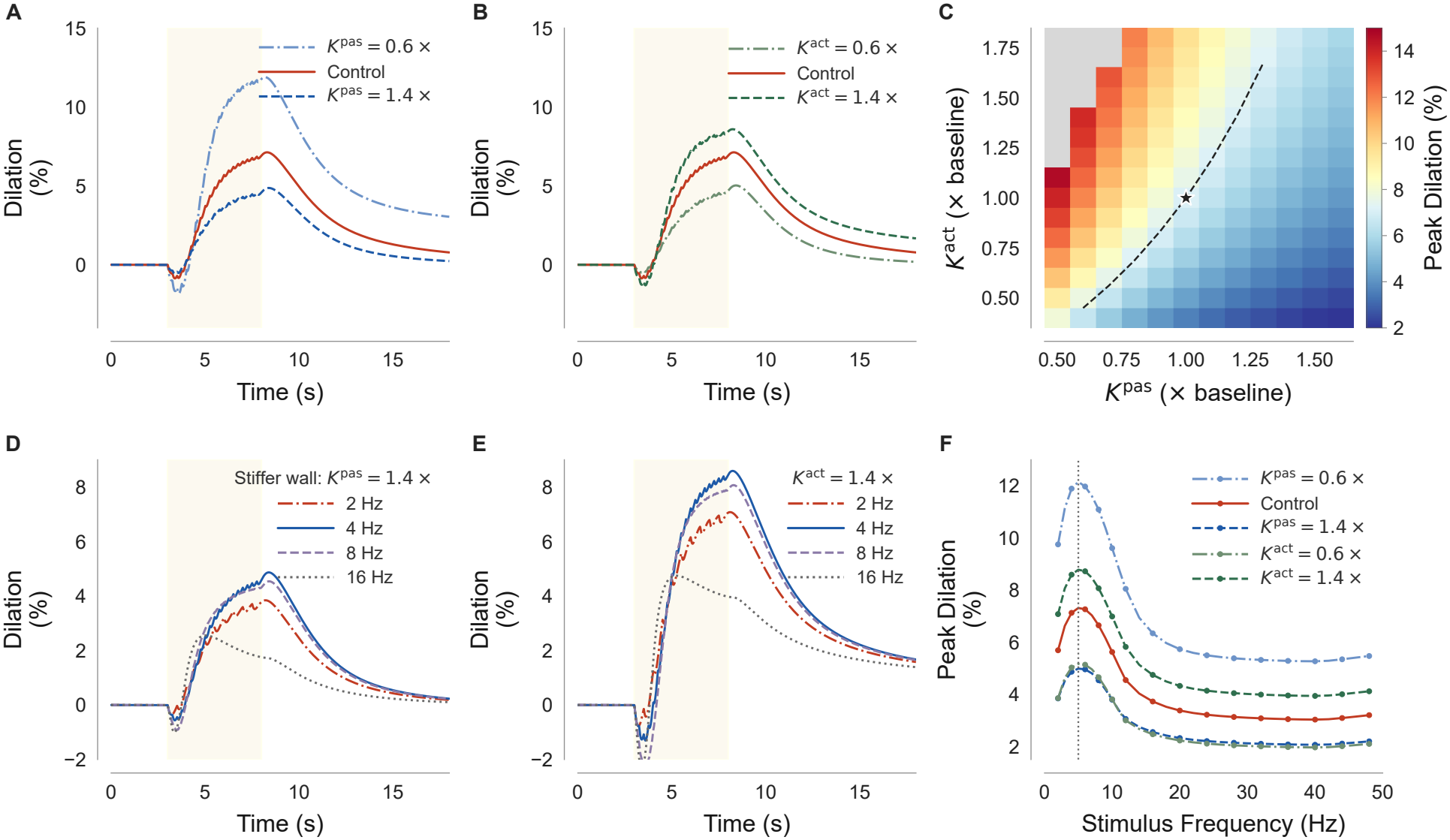
Passive stiffness and NO sensitivity regulate vascular gain but preserve frequency preference. **A**, Dilation during the 4-Hz, 5-s protocol at 0.6*×*, 1*×*, and 1.4*×* the baseline passive exponent *K*^pas^. **B**, The same protocol at 0.6 *×*, 1*×*, and 1.4*×* the baseline NO sensitivity *K*^act^. **C**, Peak dilation across the jointly balanced *K*^pas^ *× K*^act^ sweep. The star marks control, the dashed curve is the control-equivalent iso-response contour, and gray cells are mechanically invalid and excluded from interpretation. **D**, Frequency-dependent dilation for a stiffer wall (*K*^pas^ = 1.4*×* baseline). **E**, Frequency-dependent dilation for higher NO sensitivity (*K*^act^ = 1.4*×* baseline). **F**, Complete frequency responses for low, control, and high *K*^pas^ or *K*^act^. The dotted line marks 5 Hz.

Having established that wall stiffness and NO sensitivity can compensate in response amplitude, we examined whether they also alter the frequency preference that we previously identified. We compared the frequency-dependent dilation curves across selected vascular parameter settings. Across the frequency sweeps, changing wall stiffness or NO sensitivity moves the response curves up or down but leaves their overall shape and ordering largely intact (Fig. 4D,E). Even when peak dilation changes by more than twofold, every valid condition remains strongest near 5 Hz and weakens at higher frequencies (Fig. 4F). The neuronal and neurovascular modules therefore set the frequency preference in this model, while the wall determines how strongly that selected signal is expressed. A reduced vascular response can thus reflect a change in downstream gain without implying that the temporal filtering of the upstream signal has changed.

### 2.5 Downstream dynamics integrate irregular neuronal firing into slow vascular responses

The controlled sweeps establish how the model responds to individual stimulus frequencies and durations. We next asked how its downstream dynamics transform recorded neuronal activity containing fluctuations across multiple timescales. Here, we replace the output of the neuronal firing module with population firing recorded from 112 primary visual cortex units during natural-movie viewing to drive the other two downstream modules ^30,31^. The firing trace was shifted to the model’s basal firing rate and clipped to its admissible range, replacing the output of the neuronal module while retaining the calibrated downstream equations. The resulting dilation and tissue-oxygen traces are model predictions.

Rapid fluctuations in firing produced broad, slowly varying changes in arteriolar radius (Fig. 5A,B). Individual firing bursts did not appear one-for-one in the radius trace; instead, dilation varied smoothly over several seconds. This smoothing was also evident within individual movie repeats (Fig. S6). Across 18 technical repeats from the same recording session, frequencies above 1 Hz accounted for 63.2% of firing power but only 0.8% of dilation power within the analyzed 0.1–20 Hz band (Fig. 5E). The change in spectral composition shows that the vascular response involves more than a temporal delay: dilation concentrates its variability at slower timescales, even when the neuronal input contains substantial high-frequency activity.

**Figure 5.**
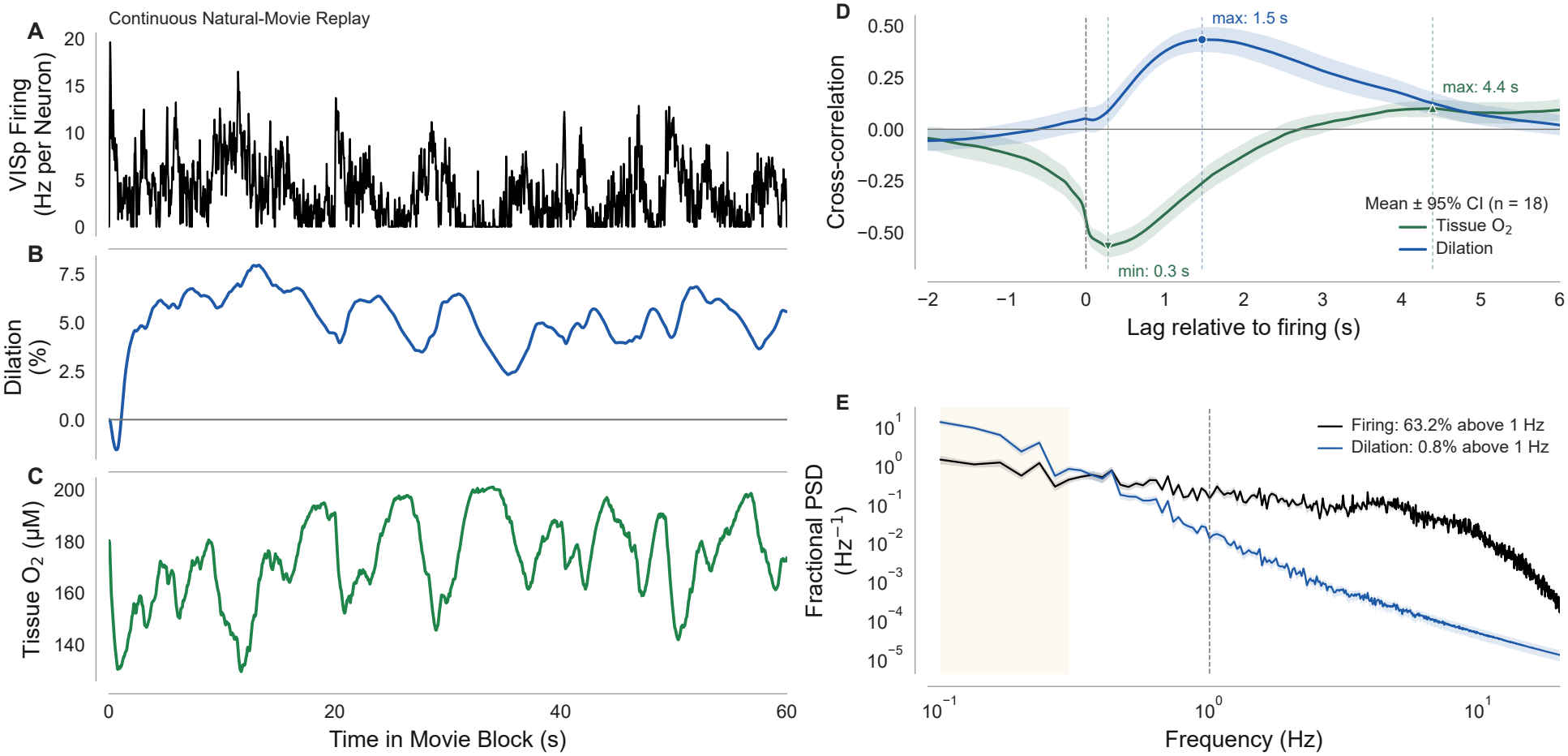
Realistic neuronal activity produces slow, phase-ordered vascular dynamics. **A**, Mean firing rate per quality-filtered VISp unit during the first 60 s of Allen session 732592105 replay (112 units). **B**, Modeled arteriolar dilation driven by the matched continuous firing input assuming start at rest. **C**, Modeled tissue oxygen concentration. **D**, Normalized cross-correlations of firing with modeled tissue O_2_ concentration and dilation. Each of 18 aligned repeats was mean-centered before correlation; positive lag means that the modeled signal follows firing. Solid curves show the across-repeat mean and shading the 95% confidence interval. Markers and same-colored dashed lines identify the positive-lag tissue-O_2_ minimum (0.3 s), dilation maximum (1.5 s), and tissue-O_2_ maximum (4.4 s). **E**, Firing and dilation periodograms from 0.1 to 20 Hz, with each repeat normalized by its total power in that range before averaging; shading denotes SEM. Frequencies above 1 Hz contain 63.2% of firing power but only 0.8% of dilation power. The pale band marks 0.1–0.3 Hz. Panels **D** and **E** pool 18 technical repeats from two continuous movie blocks.

Temporal integration was accompanied by distinct relationships between firing, dilation, and tissue oxygen (Fig. 5C,D). The mean firing–oxygen cross-correlation reached its minimum at a positive lag of 0.3 s, whereas the firing–dilation correlation peaked at 1.5 s. A later positive firing–oxygen correlation peaked at 4.4 s. This ordering is consistent with an early increase in oxygen consumption followed by delayed dilation and oxygen replenishment. Tissue oxygen thus reflects both the immediate metabolic consequences of firing and the slower vascular response it recruits. These correlation lags characterize the response to this recorded input, rather than fixed delays of the model.

The intermediate states show how the downstream processes generate this transformation (Fig. S7). Calcium integrates rapid firing fluctuations, and NOS recruitment further smooths the drive to NO production. Oxygen availability modulates this signal, linking the metabolic response back to vascular regulation. Changes in NO-dependent active tension then interact with passive restoring forces and the distending pressure to determine the radius trajectory. Because the replay bypasses the neuronal module, it establishes that the modeled downstream dynamics are sufficient to produce slow vascular fluctuations from irregular firing. Together with the controlled-stimulation results, this identifies two stages of temporal processing: neuronal adaptation shapes which stimulus patterns generate effective firing, while downstream signaling and mechanics determine how that firing is expressed as dilation. This also demonstrates that the model is capable of making predictions from experimental recordings.

## 3 Discussion

We developed a mechanistic dynamical model that connects neuronal stimulation to arteriolar dilation through adaptive firing, neurovascular signaling, and vessel-wall mechanics. After calibration, the model accounts for the amplitude and time course of the whisker-evoked radius response and provides access to the intermediate processes producing it. Coupling blood flow back to tissue oxygen also allows the vascular response to influence the conditions under which vasoactive signals are generated. This framework makes it possible to examine how the temporal structure of neuronal activity and the properties of the vessel jointly determine functional hyperemia.

The coupled dynamics provide a mechanistic framework for interpreting the nonlinear relationships between neuronal activity and blood flow reported in sensory cortex ^9,10^. The intermediate-frequency preference is already constrained by the neuronal calibration; the coupled simulations show how it is transmitted to dilation. Simultaneous firing and dilation measurements under changes in stimulus history could test whether vascular frequency dependence follows changes in neuronal adaptation. Once sustained stimulation brings the dilatory drive and wall forces close to balance, extending the stimulus mainly prolongs elevated flow. Peak dilation and cumulative flow therefore capture different consequences of neuronal activation. The recorded-input replay adds a complementary perspective: bypassing the neuronal module reveals how downstream dynamics smooth irregular firing into slower vascular fluctuations. Together, these analyses distinguish the selection of effective stimulus patterns from the integration of the neuronal activity that reaches the vessel.

Vascular properties determine how strongly that activity is expressed as dilation. Across the tested conditions, changes in passive stiffness and NO sensitivity substantially alter response amplitude while leaving the preferred stimulus frequency nearly unchanged. Their compensation also allows similar peak dilation to arise from different combinations of mechanical resistance and vasoactive responsiveness. This is relevant to aging and hypertension, where changes in vascular structure and signaling can coexist ^7,28^. Although these parameter sweeps do not constitute a disease model, they demonstrate why a change in dilation amplitude alone cannot establish whether neuronal drive, vascular signaling, or wall mechanics has changed.

The model makes the links between neuronal input, vasoactive signaling, and mechanical response explicit. Existing neurovascular-unit models already couple cellular signaling to vascular dynamics ^20^, while hemodynamic models describe how flow, volume, and oxygen extraction contribute to BOLD contrast^14^. The present formulation focuses on tracing the path from neuronal drive to arteriolar radius with a small number of state variables. The same equations can be examined under controlled pulse trains, driven by mapped neuronal recordings, and perturbed to assess selected signaling or mechanical contributions. The present model predicts vascular and tissue-oxygen dynamics but does not calculate BOLD contrast. Coupling its outputs to a model of venous blood volume and deoxyhemoglobin would allow the consequences of neuronal and vascular perturbations to be examined at the level of the imaging signal.

The experimental constraints also limit the conclusions that can be drawn from the model. Calibration to one vascular waveform does not uniquely identify the underlying parameters or establish their transferability across conditions. The recorded-input replay extends the range of neuronal inputs examined, but its vascular outputs remain predictions because simultaneous vascular measurements are unavailable, and their amplitudes depend on the input mapping. The predicted early oxygen decrease also requires testing across physiological states: measurements in mouse olfactory bulb found a small vascular oxygen dip under some anesthetized conditions but no detectable dip in awake animals in that preparation ^32^.

The model’s biological scope is limited to a single excitatory neuronal population and an effective NO-mediated vasodilatory pathway. It omits inhibitory interneurons, alternative dilatory signals, and dedicated vasoconstrictive pathways. These omissions include interactions among NO, 20-HETE, and EET signaling during whisker-evoked hyperemia ^33^, as well as COX-2-derived prostaglandin signaling through which strong pyramidal-cell activation can recruit arteriolar constriction ^34^. These omissions matter because different interneuron populations can elicit distinct dilatory and constrictive vascular responses ^35,36^. Although a transient reduction in NO can produce constriction in the present model, this does not represent active constrictive signaling, such as the neuropeptide pathway ^36^ or astrocyte-mediated constriction ^37^. Extending the neuronal module to include excitatory and inhibitory populations and astrocytes ^38^, with appropriate cell-specific vasoactive pathways, would allow the model to examine how their relative recruitment changes the amplitude, timing, and direction of the vascular response. Such extensions should be constrained by selective manipulation of neuronal populations and simultaneous measurements of neuronal and vascular activity.

The model also reduces spatial organization to a uniform cylindrical vessel coupled to a well-mixed tissue compartment. Blood flow replenishes oxygen through a lumped supply term, but the equations do not resolve NO diffusion, oxygen transport along vessels and into tissue, spatial variations in perfusion, or branching vascular geometry. Spatially resolved measurements show that tissue oxygen responses vary with baseline oxygenation and proximity to vessels, a heterogeneity that the well-mixed compartment cannot represent^39^. These features influence the distribution of oxygen delivery and tissue oxygenation ^26^. Coupling the local dynamics to a vascular network with explicit blood flow and molecular transport would allow the model to test how vessel geometry, flow redistribution, and spatially distributed neuronal activity shape functional hyperemia. Joint neuronal, vascular, and spatial oxygen measurements would be needed to constrain these extensions and evaluate their predictions beyond the current calibration dataset. This would extend the framework from the response of a representative arteriole to the coordination of blood supply across active tissue.

## Materials and Methods

### Model implementation and numerical solution

Simulations used the governing equations presented in Results 2.1. The firing-rate and adaptation equations (Eqs. 1–2) follow recurrent population models with slow negative feedback ^22,23^. Equation 3 is an effective linear accumulation-and-relaxation model for the neuronal calcium signal. The NOS, NO, and oxygen equations (Eqs. 4–7) use reduced production, clearance, and supply–consumption terms informed by models of NO biochemistry and neurovascular coupling ^16,20^. Equation 9 expresses Laplace force balance with viscous wall motion. The active- and passive-tension laws (Eqs. 10–11) are phenomenological forms adopted here; the active law summarizes NO-mediated smooth-muscle relaxation, which has been modeled in greater biochemical detail by Yang et al. ^15^ .

The oxygen balance distinguishes dissolved tissue oxygen concentration, [O_2_]^tis^, from arterial and venous blood oxygen contents, [O_2_]^art^ and [O_2_]^ven^, which are dominated by hemoglobin-bound oxygen. All three are expressed in *µ*M, but tissue concentration is defined per tissue volume and blood content per blood volume. Tissue concentration is converted to partial pressure through the effective solubility coefficient *α*^tis^. Assuming instantaneous equilibration of oxygen partial pressure between the well-mixed tissue and the blood leaving the compartment gives

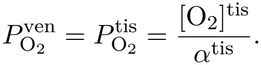

Equal partial pressures do not imply equal tissue and blood oxygen concentrations because blood also carries hemoglobin-bound oxygen.

The fraction of hemoglobin oxygen-binding sites occupied in venous blood is approximated by the Hill relation,

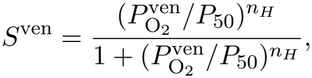

where *P*_50_ is the oxygen partial pressure at 50% hemoglobin saturation, and the dimensionless Hill coefficient *n*_*H*_ describes cooperative oxygen binding and controls the steepness of the saturation curve. Approximating arterial hemoglobin as fully saturated and neglecting the small dissolved-oxygen contribution in blood, we use the fixed arterial oxygen content as the blood’s oxygen-carrying capacity, so [O_2_]^ven^ = [O_2_]^art^*S*^ven^. Substituting the pressure-equilibration relation gives Eq. 8, which calculates venous oxygen content algebraically from the tissue state. The difference [O_2_]^art^ − [O_2_]^ven^ is the oxygen extracted per blood volume; multiplication by *Q*(*r*) and division by *V* ^tis^ gives the supply term in Eq. 6.

We fixed [O_2_]^art^ = 8 mM and *P*_50_ = 40 mmHg; the latter is consistent with measurements of mouse erythrocyte oxygen affinity and the value used in studies of awake mouse brain oxygenation ^40,41^. The values *α*^tis^ = 5.3 *µ*M/mmHg and *n*_*H*_ = 3 are reduced-model choices for the concentration–pressure conversion and saturation curve, rather than measurements from the calibration dataset. In particular, *n*_*H*_ = 3 is a model approximation, compared with the value of 2.59 used by Lyons et al. ^41^ .

The model was implemented in Python using NumPy and SciPy. Firing-rate and adaptation dynamics were integrated with adaptive RK45 and sampled on a uniform grid. Calcium, NOS, NO, tissue oxygen, and radius were advanced by forward Euler since they are less stiff. The fitting process used a 0.25-ms timestep, later verified with a finer timestep of 0.1 ms and further repeated at 0.05 ms to verify numerical convergence. Complete equations, parameter definitions, solver settings, and numerical comparisons are provided in *SI Appendix*, Sections S1–S3.

### Experimental datasets and parameter calibration

We first fitted the neuronal parameters to digitized responses from the illustrated layer-5 pyramidal neuron in anesthetized rat barrel cortex reported by Kheradpezhouh et al. ^24^ . The targets comprised first-response timing, frequency-dependent mean firing, and cumulative-average adaptation during 3-s stimulus trains. Source uncertainties describe repeated trials for that neuron. Bounded least-squares fitting combined the targets with panel-balanced weighting, and candidate solutions were assessed for robustness of their frequency-response characteristics. The selected neuronal parameters were then held fixed during downstream calibration.

Biochemical and vascular parameters were subsequently fitted to the normalized arteriole-radius waveform for the Cav1^*−*/*−*^; eNOS^+/+^ condition in Supplementary Data 14 of Chow et al. ^8^, obtained during 4-Hz, 5-s whisker stimulation in mouse barrel cortex. This condition removes the caveolae-dependent contribution discussed in the original study while retaining eNOS, providing a target for an effective NO-centered model without isolating a neuronal source of NO. The search combined candidate screening with bounded nonlinear least-squares refinement, minimizing normalized-radius error subject to basal-state, physiological, and mechanistic constraints. The selected parameter set was used for subsequent analyses; a separately fitted nonconstricting realization was retained only for comparisons. Data processing, fitting objectives, search bounds, and selection procedures are detailed in *SI Appendix*, Section S3.

### Controlled stimulation and mechanistic perturbations

Controlled simulations used 20-ms input pulses, a stimulus onset at 3 s, and an 18-s simulation window, following a 10-s zero-input burn-in. Pulse onset times were calculated from the exact stimulus period before mapping onto the numerical grid. The reference protocol applied 4-Hz stimulation for 5 s.

For Fig. 3, frequency–duration simulations sampled 2–48 Hz in 2-Hz increments and 0.5–6 s in 0.5-s increments; displayed response maps include frequencies through 40 Hz. Duration series at 2, 4, 8, and 16 Hz extended to 10 s. A separate sweep from 2 to 12 Hz in 1-Hz increments refined the preferred-frequency estimate.

To examine the contribution of oxygen-dependent NO production, a counterfactual simulation fixed the oxygen-dependent production factor at its resting value while preserving basal production (Fig. S3). Neuronal input and the remaining equations were unchanged. This intervention differs from the independently fitted nonconstricting parameter realization.

For Fig. 4, vascular perturbations varied the passive-wall exponent *K*^pas^ from 0.5 to 1.6 times baseline and the dimensionless NO sensitivity *K*^act^ from 0.4 to 1.8 times baseline, in increments of 0.1. Each combination received the reference stimulus. The passive-tension scale was recalculated to preserve the 16-*µ*m resting radius, and wall viscosity was adjusted to preserve the local radius-response time constant. Resting active tension was held fixed. Other parameters remained fixed.

Controlled simulations were excluded from response surfaces and subsequent interpolation if states became nonfinite, radius became nonpositive, tissue oxygen left 50–400 *µ*M, or normalized radius left 0.75–1.35. Protocols and perturbation definitions are detailed in *SI Appendix*, Sections S4–S5.

### Recorded neuronal input and replay

For Fig. 5, recorded population activity was obtained from the Allen Visual Coding Neuropixels dataset through AllenSDK ^30,31^. The selected wild-type Brain Observatory 1.1 session contained 112 primary visual cortex units meeting the specified quality criteria: ISI violations below 0.5, amplitude cutoff below 0.1, and presence ratio above 0.9. Spikes were counted in 10-ms bins, converted to mean firing rate per retained unit, and smoothed with a Gaussian kernel of 20-ms standard deviation.

The mean firing rate across duration-matched spontaneous gray-screen intervals defined the source baseline. Fluctuations relative to this baseline were added to the model’s basal firing rate and clipped to its admissible range. The mapped signal replaced the output of the neuronal module and directly drove the unchanged downstream equations. A 10-s constant-anchor burn-in preceded each continuous replay.

Two movie blocks each contained ten 30-s repeats. The first repeat of each block was excluded from correlation and spectral analyses to avoid the block-onset transient, leaving 18 technical repeats from one session. Raw-rate mappings and constant-mean inputs were retained as sensitivity controls. Matched and raw mappings settle to different post-burn-in vascular reference states, which must be considered when comparing their response amplitudes. No simultaneous vascular or tissue-oxygen recordings were available; all downstream traces are therefore predictions. Preprocessing and mapping diagnostics are provided in *SI Appendix*, Section S6.

### Response measures and statistical summaries

Peak dilation was defined as the maximum of 100(*r*/*r*_*w*_ *−* 1) after stimulus onset. Duration saturation was assessed using the first sampled duration reaching 95% of the peak dilation elicited by the 10-s stimulus at the same frequency. Preferred frequency was determined from peak dilation across the sampled frequency grid.

Cumulative excess flow was calculated as

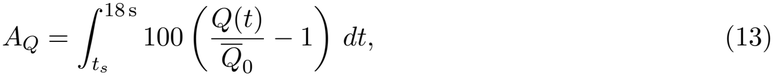

where 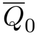 is the prestimulus mean flow. Positive and negative departures from baseline were retained. This measure has units of % s and represents integrated relative flow change rather than absolute delivered blood volume. Control-equivalent dilation contours were obtained by linear interpolation between neighboring valid NO-sensitivity values; interpolation did not cross invalid cells.

For recorded-input analyses, each repeat was mean-centered before calculating firing–response cross-correlations by FFT convolution. Correlations were normalized by the product of the two full-trace Euclidean norms and evaluated over *±*6 s. Positive lag indicates that the modeled response follows firing. The displayed intervals describe variation among technical repeats, not biological or parameter uncertainty. Reported extrema are input-specific correlation lags.

Firing and dilation periodograms were calculated separately for each repeat. Each spectrum was normalized by its own integrated power over 0.1–20 Hz before averaging; shading represents SEM across repeats. Fractions above 1 Hz therefore compare the spectral composition of the two signals rather than absolute transfer gain. Detailed calculations are provided in *SI Appendix*, Sections S4–S6.

## Generative AI usage

Generative AI was used to assist with numerical analyses, plotting code, document formatting, and LaTeX preparation. The authors directed this work and retain responsibility for the code, analyses, figures, references, and scientific conclusions.

## Data and Code Availability

All code and data will be publicly available upon publication. During peer review, code and data will be provided upon request.

## References

[1] David Attwell, Alastair M. Buchan, Serge Charpak, Martin Lauritzen, Brian A. MacVicar, and Eric A. Newman. Glial and neuronal control of brain blood flow. Nature, 468(7321):232–243, November 2010. ISSN 0028-0836, 1476-4687. doi: 10.1038/nature09613. URL https://www.nature.com/articles/nature09613.

[2] Costantino Iadecola. The Neurovascular Unit Coming of Age: A Journey through Neurovascular Coupling in Health and Disease. Neuron, 96(1):17–42, September 2017. ISSN 08966273. doi: 10.1016/j.neuron.2017.07.030. URL https://linkinghub.elsevier.com/retrieve/pii/S0896627317306529.

[3] Elizabeth M.C. Hillman. Coupling Mechanism and Significance of the BOLD Signal: A Status Report. Annual Review of Neuroscience, 37(1):161–181, July 2014. ISSN 0147-006X, 1545-4126. doi: 10.1146/annurev-neuro-071013-014111. URL https://www.annualreviews.org/doi/10.1146/annurev-neuro-071013-014111.

[4] Patrick J Drew. Vascular and neural basis of the BOLD signal. Current Opinion in Neurobiology, 58:61–69, October 2019. ISSN 09594388. doi: 10.1016/j.conb.2019.06.004. URL https://linkinghub.elsevier.com/retrieve/pii/S0959438818302575.

[5] Clare Howarth, Anusha Mishra, and Catherine N Hall. More than just summed neuronal activity: how multiple cell types shape the BOLD response. Philosophical Transactions of the Royal Society B, 376(1815):20190630, 2021. doi: 10.1098/rstb.2019.0630. URL https://doi.org/10.1098/rstb.2019.0630.

[6] Richard B. Buxton. Dynamic models of BOLD contrast. NeuroImage, 62(2):953–961, August 2012. ISSN 10538119. doi: 10.1016/j.neuroimage.2012.01.012. URL https://linkinghub.elsevier.com/retrieve/pii/S1053811912000158.

[7] Anna Csiszar, Stefano Tarantini, Gábor A. Fülöp, Tamas Kiss, M. Noa Valcarcel-Ares, Veronica Galvan, Zoltan Ungvari, and Andriy Yabluchanskiy. Hypertension impairs neurovascular coupling and promotes microvascular injury: role in exacerbation of Alzheimer’s disease. GerozScience, 39(4):359–372, August 2017. ISSN 2509-2723. doi: 10.1007/s11357-017-9991-9. URL https://doi.org/10.1007/s11357-017-9991-9.

[8] Brian W. Chow, Vicente Nuñez, Luke Kaplan, Adam J. Granger, Karina Bistrong, Hannah L. Zucker, Payal Kumar, Bernardo L. Sabatini, and Chenghua Gu. Caveolae in CNS arterioles mediate neurovascular coupling. Nature, 579(7797):106–110, March 2020. ISSN 0028-0836, 1476-4687. doi: 10.1038/s41586-020-2026-1. URL https://www.nature.com/articles/s41586-020-2026-1.

[9] Myles Jones, Nicola Hewson-Stoate, John Martindale, Peter Redgrave, and John Mayhew. Nonlinear coupling of neural activity and CBF in rodent barrel cortex. NeuroImage, 22(2): 956–965, 2004. doi: 10.1016/j.neuroimage.2004.02.007. URL https://doi.org/10.1016/j.neuroimage.2004.02.007.

[10] Nicola Hewson-Stoate, Myles Jones, John Martindale, Jason Berwick, and John Mayhew. Further nonlinearities in neurovascular coupling in rodent barrel cortex. NeuroImage, 24(2): 565–574, 2005. doi: 10.1016/j.neuroimage.2004.08.040. URL https://doi.org/10.1016/j.neuroimage.2004.08.040.

[11] Henrik W. Hoffmeyer, Pia Enager, Kirsten J. Thomsen, and Martin J. Lauritzen. Nonlinear neurovascular coupling in rat sensory cortex by activation of transcallosal fibers. Journal of Cerebral Blood Flow & Metabolism, 27(3):575–587, 2007. doi: 10.1038/sj.jcbfm.9600372. URL https://doi.org/10.1038/sj.jcbfm.9600372.

[12] John Martindale, Jason Berwick, Chris Martin, Yazhuo Kong, Ying Zheng, and John Mayhew. Long duration stimuli and nonlinearities in the neural-haemodynamic coupling. Journal of Cerebral Blood Flow & Metabolism, 25(5):651–661, 2005. doi: 10.1038/sj.jcbfm.9600060.

[13] Giuseppe Gagliano, Anita Monteverdi, Stefano Casali, Umberto Laforenza, Claudia A. M. Gandini Wheeler-Kingshott, Egidio D’Angelo, and Lisa Mapelli. Non-Linear Frequency Dependence of Neurovascular Coupling in the Cerebellar Cortex Implies Vasodilation–Vasoconstriction Competition. Cells, 11(6):1047, March 2022. ISSN 2073-4409. doi: 10.3390/cells11061047. URL https://www.mdpi.com/2073-4409/11/6/1047.

[14] Richard B. Buxton, Kâmil Uludağ, David J. Dubowitz, and Thomas T. Liu. Modeling the hemodynamic response to brain activation. NeuroImage, 23(Supplement 1):S220–S233, 2004. doi: 10.1016/j.neuroimage.2004.07.013. URL https://doi.org/10.1016/j.neuroimage.2004.07.013.

[15] Jin Yang, John W. Clark, Robert M. Bryan, and Claudia S. Robertson. Mathematical modeling of the nitric oxide/cGMP pathway in the vascular smooth muscle cell. American Journal of Physiology-Heart and Circulatory Physiology, 289(2):H886–H897, August 2005. ISSN 0363-6135, 1522-1539. doi: 10.1152/ajpheart.00216.2004. URL https://www.physiology.org/doi/10.1152/ajpheart.00216.2004.

[16] Kejing Chen and Aleksander S. Popel. Theoretical analysis of biochemical pathways of nitric oxide release from vascular endothelial cells. Free Radical Biology and Medicine, 41(4):668–680, August 2006. ISSN 08915849. doi: 10.1016/j.freeradbiomed.2006.05.009. URL https://linkinghub.elsevier.com/retrieve/pii/S0891584906003200.

[17] A. Comerford, M. J. Plank, and T. David. Endothelial Nitric Oxide Synthase and Calcium Production in Arterial Geometries: An Integrated Fluid Mechanics/Cell Model. Journal of Biomechanical Engineering, 130(1):011010, February 2008. ISSN 0148-0731. doi: 10.1115/1.2838026. URL https://doi.org/10.1115/1.2838026.

[18] Krishna Sriram, Justin G. Laughlin, Padmini Rangamani, and Daniel M. Tartakovsky. Shear-Induced Nitric Oxide Production by Endothelial Cells. Biophysical Journal, 111(1):208–221, July 2016. ISSN 00063495. doi: 10.1016/j.bpj.2016.05.034. URL https://linkinghub.elsevier.com/retrieve/pii/S0006349516303599.

[19] Tianxiang Ma, Xiao Liu, Quan Ren, Zhexi Zhang, Xiaoning Sun, Yuehong Zheng, Xiaoyan Deng, Xiaojun Yu, and Yubo Fan. Flow-mediated dilation analysis coupled with nitric oxide transport to enhance the assessment of endothelial function. Journal of Applied Physiology, 131(1):1–14, July 2021. ISSN 8750-7587, 1522-1601. doi: 10.1152/japplphysiol.00039.2021. URL https://journals.physiology.org/doi/10.1152/japplphysiol.00039.2021.

[20] Kathrin Dormanns, Richard G. Brown, and Tim David. The role of nitric oxide in neurovascular coupling. Journal of Theoretical Biology, 394:1–17, 2016. doi: 10.1016/j.jtbi.2016.01.009. URL https://doi.org/10.1016/j.jtbi.2016.01.009.

[21] Carl C. H. Petersen. Sensorimotor processing in the rodent barrel cortex. Nature Reviews Neuroscience, 20(9):533–546, September 2019. ISSN 1471-003X, 1471-0048. doi: 10.1038/s41583-019-0200-y. URL https://www.nature.com/articles/s41583-019-0200-y.

[22] Daniel Levenstein, György Buzsáki, and John Rinzel. NREM sleep in the rodent neocortex and hippocampus reflects excitable dynamics. Nature Communications, 10(1):2478, 2019. doi: 10.1038/s41467-019-10327-5. URL https://www.nature.com/articles/s41467-019-10327-5.

[23] Hugh R. Wilson and Jack D. Cowan. Excitatory and Inhibitory Interactions in Localized Populations of Model Neurons. Biophysical Journal, 12(1):1–24, January 1972. ISSN 00063495. doi: 10.1016/S0006-3495(72)86068-5. URL https://linkinghub.elsevier.com/retrieve/pii/S0006349572860685.

[24] Ehsan Kheradpezhouh, Mehdi Adibi, and Ehsan Arabzadeh. Response dynamics of rat barrel cortex neurons to repeated sensory stimulation. Scientific Reports, 7(1):11445, September 2017. ISSN 2045-2322. doi: 10.1038/s41598-017-11477-6. URL https://www.nature.com/articles/s41598-017-11477-6.

[25] Mehdi Adibi and Ilan Lampl. Sensory Adaptation in the Whisker-Mediated Tactile System: Physiology, Theory, and Function. Frontiers in Neuroscience, 15:770011, October 2021. ISSN 1662-453X. doi: 10.3389/fnins.2021.770011. URL https://www.frontiersin.org/articles/10.3389/fnins.2021.770011/full.

[26] Timothy W. Secomb, Kenneth V. Bullock, David A. Boas, and Sava Sakadžić. The mass transfer coefficient for oxygen transport from blood to tissue in cerebral cortex. Journal of Cerebral Blood Flow & Metabolism, 40(8):1634–1646, 2020. doi: 10.1177/0271678X19870068. URL https://doi.org/10.1177/0271678X19870068.

[27] Christoph Leithner and Georg Royl. The Oxygen Paradox of Neurovascular Coupling. Journal of Cerebral Blood Flow & Metabolism, 34(1):19–29, January 2014. ISSN 0271-678X, 1559-7016. doi: 10.1038/jcbfm.2013.181. URL https://journals.sagepub.com/doi/10.1038/jcbfm.2013.181.

[28] Monica M. Santisteban, Costantino Iadecola, and Daniela Carnevale. Hypertension, neurovascular dysfunction, and cognitive impairment. Hypertension, 80(1):22–34, 2023. doi: 10.1161/HYPERTENSIONAHA.122.18085. URL https://doi.org/10.1161/HYPERTENSIONAHA.122.18085.

[29] Juan L. Presa, Fernando Saravia, Zsolt Bagi, and Jessica A. Filosa. Vasculo-Neuronal Coupling and Neurovascular Coupling at the Neurovascular Unit: Impact of Hypertension. Frontiers in Physiology, 11:584135, 2020. doi: 10.3389/fphys.2020.584135. URL https://doi.org/10.3389/fphys.2020.584135.

[30] Joshua H. Siegle, Xiaoxuan Jia, Séverine Durand, Sam Gale, Corbett Bennett, Nile Graddis, Greggory Heller, Tamina K. Ramirez, Hannah Choi, Jennifer A. Luviano, Peter A. Groblewski, Ruweida Ahmed, Anton Arkhipov, Amy Bernard, Yazan N. Billeh, Dillan Brown, Michael A. Buice, et al. Survey of spiking in the mouse visual system reveals functional hierarchy. Nature, 592(7852):86–92, 2021. doi: 10.1038/s41586-020-03171-x.

[31] Allen Institute for Brain Science. Visual Coding–Neuropixels. AllenSDK documentation, n.d. URL https://allensdk.readthedocs.io/en/latest/visual_coding_neuropixels.html. Accessed November 5, 2026.

[32] Ali-Kemal Aydin, Camille Verdier, Emmanuelle Chaigneau, and Serge Charpak. The oxygen initial dip in the brain of anesthetized and awake mice. Proceedings of the National Academy of Sciences, 119(14):e2200205119, 2022. doi: 10.1073/pnas.2200205119. URL https://doi.org/10.1073/pnas.2200205119.

[33] Xiaoguang Liu, Chunyuan Li, John R. Falck, Richard J. Roman, David R. Harder, and Raymond C. Koehler. Interaction of nitric oxide, 20-HETE, and EETs during functional hyperemia in whisker barrel cortex. American Journal of Physiology-Heart and Circulatory Physiology, 295(2):H619–H631, 2008. doi: 10.1152/ajpheart.01211.2007. URL https://doi.org/10.1152/ajpheart.01211.2007.

[34] Benjamin Le Gac, Marine Tournissac, Esther Belzic, Sandrine Picaud, Isabelle Dusart, Hedi Soula, Dongdong Li, Serge Charpak, and Bruno Cauli. Elevated pyramidal cell firing orchestrates arteriolar vasoconstriction through COX-2-derived prostaglandin E2 signaling. eLife, 13: RP102424, 2025. doi: 10.7554/eLife.102424. URL https://doi.org/10.7554/eLife.102424.

[35] Bruno Cauli, Xin-Kang Tong, Armelle Rancillac, Nella Serluca, Bertrand Lambolez, Jean Rossier, and Edith Hamel. Cortical GABA Interneurons in Neurovascular Coupling: Relays for Subcortical Vasoactive Pathways. Journal of Neuroscience, 24(41):8940–8949, 2004. doi: 10.1523/JNEUROSCI.3065-04.2004.

[36] Hana Uhlirova, Kıvılcım Kılıç, Peifang Tian, Martin Thunemann, Michèle Desjardins, Payam A. Saisan, Sava Sakadžić, Torbjørn V. Ness, Celine Mateo, Qun Cheng, Kimberly L. Weldy, Florence Razoux, Matthieu Vandenberghe, Jonathan A. Cremonesi, Christopher G. L. Ferri, Krystal Nizar, Vishnu B. Sridhar, Tyler C. Steed, Maxim Abashin, Yeshaiahu Fainman, Eliezer Masliah, Srdjan Djurovic, Ole A. Andreassen, Gabriel A. Silva, David A. Boas, David Kleinfeld, Richard B. Buxton, Gaute T. Einevoll, Anders M. Dale, and Anna Devor. Cell Type Specificity of Neurovascular Coupling in Cerebral Cortex. eLife, 5:e14315, 2016. doi: 10.7554/eLife.14315.

[37] Sean J. Mulligan and Brian A. MacVicar. Calcium transients in astrocyte endfeet cause cerebrovascular constrictions. Nature, 431(7005):195–199, 2004. doi: 10.1038/nature02827.

[38] Federico Tesler, Marja-Leena Linne, and Alain Destexhe. Modeling the relationship between neuronal activity and the BOLD signal: contributions from astrocyte calcium dynamics. Scientific Reports, 13(1):6451, 2023. doi: 10.1038/s41598-023-32618-0.

[39] Anna Devor, Sava Sakadžić, Payam A. Saisan, Mohammad A. Yaseen, Emmanuel Roussakis, Vivek J. Srinivasan, Sergei A. Vinogradov, Bruce R. Rosen, Richard B. Buxton, Anders M. Dale, and David A. Boas. “Overshoot” of O2 Is Required to Maintain Baseline Tissue Oxygenation at Locations Distal to Blood Vessels. Journal of Neuroscience, 31(38):13676–13681, 2011. doi: 10.1523/JNEUROSCI.1968-11.2011.

[40] Kou Uchida, Michael P. Reilly, and Toshio Asakura. Molecular Stability and Function of Mouse Hemoglobins. Zoological Science, 15(5):703–706, 1998. doi: 10.2108/zsj.15.703. URL https://doi.org/10.2108/zsj.15.703.

[41] Declan G. Lyons, Alexandre Parpaleix, Morgane Roche, and Serge Charpak. Mapping oxygen concentration in the awake mouse brain. eLife, 5:e12024, 2016. doi: 10.7554/eLife.12024. URL https://elifesciences.org/articles/12024.

