## Supplemental File for "A mechanistic model for neuronal regulation of arteriolar blood flow in the mouse brain"


Guanhua Sun

Charles S. Peskin


#### Contents



**S1 Model equations and notation** **2**
- S1.1 Firing-rate and adaptation dynamics 2
- S1.2 Calcium, NOS, and NO 2
- S1.3 Blood flow and tissue oxygen balance 3
- S1.4 Vascular wall mechanics 4

**S2 Resting state and numerical methods** **5**
- S2.1 Resting-state constraints 5
- S2.2 Numerical integration and initialization 5
- S2.3 Numerical verification 6

**S3 Parameter estimation** **6**
- S3.1 Neuronal data and fitting objective 6
- S3.2 Neuronal parameter search and selection 7
- S3.3 Vascular data and fitting objective 7
- S3.4 Vascular parameter search and selection 8
- S3.5 Reference parameter set and alternative fit 8
- S3.6 Parameter values 8

**S4 Controlled stimulation and mechanistic analyses** **11**
- S4.1 Pulse trains and reference stimulus 11
- S4.2 Frequency and duration protocols 11
- S4.3 Response measures and exclusion criteria 11
- S4.4 Duration saturation and frequency mechanism 11
- S4.5 Removing oxygen dependence from NO production 12

**S5 Vascular stiffness and NO sensitivity** **12**
- S5.1 Preserving resting radius and relaxation time 12
- S5.2 Parameter ranges and equal-response contour 12

**S6 Simulations driven by recorded neuronal activity** **13**
- S6.1 Allen data selection and preprocessing 13
- S6.2 Baseline adjustment and initialization 13
- S6.3 Temporal correlations 14
- S6.4 Spectral analysis 14
- S6.5 Intermediate model variables 14

**Supplementary figures** **15**

### S1 Model equations and notation

The model couples neuronal firing and adaptation to calcium-dependent nitric oxide signaling, tissue oxygen balance, and arteriolar wall mechanics. The seven state variables are

$$y(t) = \big(f, a, [\mathrm{Ca}], [\mathrm{NOS}], [\mathrm{NO}], [\mathrm{O}_2]^{\mathrm{tis}}, r\big).$$

Venous oxygen content, wall tension, and blood flow are calculated from these states. Time is expressed in milliseconds in the differential equations. Calcium is expressed in nM, with its absolute scale fixed by an assumed resting concentration of 75 nM. Absolute calcium and NO concentrations were not independently calibrated against measurements. Effective NOS activity and wall tension use model-specific scales; their fitted values are not uniquely determined molecular or material constants.

#### S1.1 Firing-rate and adaptation dynamics

Let $\sigma(z) = (1 + e^{-z})^{-1}$ and define the sigmoidal response functions

$$F_\infty(x) = f_{\max}\sigma(x - x_{\mathrm{th}}), \qquad A_\infty(f) = \sigma(k(f - f_{\mathrm{th}})). \tag{S1}$$

The mean-field firing rate $f$ in Hz and dimensionless adaptation state $a$ obey

$$\frac{df}{dt} = \frac{-f + F_\infty(wf - ba + I(t))}{\tau_f}, \tag{S2}$$

$$\frac{da}{dt} = \frac{-a + A_\infty(f)}{\tau_a}. \tag{S3}$$

Here $x_{\mathrm{th}}$ is the firing-response threshold and $f_{\mathrm{th}}$ is the adaptation threshold. The functions $F_\infty$ and $A_\infty$ give the steady responses to fixed values of their arguments; they do not denote the resting state of the coupled system. The zero-input equilibrium is defined implicitly by

$$f_0 = F_\infty(wf_0 - ba_0), \qquad a_0 = A_\infty(f_0). \tag{S4}$$

The neuronal parameters were fitted independently to the neuronal responses of Kheradpezhouh et al.[1]; its equilibrium is $f_0 = 0.182$ Hz and $a_0 = 0.155$.

#### S1.2 Calcium, NOS, and NO

The firing-dependent calcium term is proportional to the deviation from the resting firing rate, while calcium relaxes toward its resting level:

$$\frac{d[\mathrm{Ca}]}{dt} = \alpha_{\mathrm{Ca}}(f - f_0) - \frac{[\mathrm{Ca}] - [\mathrm{Ca}]_0}{\tau_{\mathrm{Ca}}}. \tag{S5}$$

The variables $[\mathrm{Ca}]$, $[\mathrm{Ca}]_0$, and the half-activation parameter $K_{\mathrm{Ca}}$ are expressed in nM; the gain $\alpha_{\mathrm{Ca}}$ has units of nM/(Hz ms). Calcium drives effective NOS activity through

$$\frac{d[\mathrm{NOS}]}{dt} = V_{\mathrm{NOS}}\frac{[\mathrm{Ca}]}{[\mathrm{Ca}] + K_{\mathrm{Ca}}} - \lambda_{\mathrm{NOS}}[\mathrm{NOS}]. \tag{S6}$$

Here $V_{\mathrm{NOS}}$ is the maximum effective NOS-recruitment rate and $K_{\mathrm{Ca}}$ is its calcium half-activation scale. The state [NOS] represents effective NOS activity without distinguishing neuronal, endothelial, or other cellular sources. The oxygen-dependent NO production rate and NO balance are

$$p_{\mathrm{NO}}([\mathrm{NOS}], [\mathrm{O}_2]^{\mathrm{tis}}) = [\mathrm{NOS}] V_{\max} \frac{[\mathrm{O}_2]^{\mathrm{tis}}}{[\mathrm{O}_2]^{\mathrm{tis}} + K_{\mathrm{O}_2}}, \tag{S7}$$

$$\frac{d[\mathrm{NO}]}{dt} = p_{\mathrm{NO}} - \lambda_{\mathrm{NO}}[\mathrm{NO}]. \tag{S8}$$

#### S1.3 Blood flow and tissue oxygen balance

For a segment with fixed pressure drop $\Delta p_{\mathrm{ax}}$, length $L$, and apparent blood viscosity $\mu$, the Hagen–Poiseuille flow is

$$Q(r) = \frac{\pi \Delta p_{\mathrm{ax}}\, r^4}{8 \mu L}. \tag{S9}$$

The ODE system uses milliseconds as its time unit, so the flow entering the oxygen balance is evaluated in nL/ms. With $\Delta p_{\mathrm{ax}}$ in mmHg, $r$ and $L$ in $\mu$m, and $\mu$ in mPa s, the corresponding numerical form is

$$Q[\mathrm{nL/ms}] = \frac{\pi (133.322387)\, 10^{-6}}{8} \frac{\Delta p_{\mathrm{ax}}[\mathrm{mmHg}]\, r[\mu\mathrm{m}]^4}{\mu[\mathrm{mPa\,s}]\, L[\mu\mathrm{m}]}. \tag{S10}$$

Flow values reported in tables and simulation outputs are expressed in nL/s. Relative flow is independent of this reporting convention and satisfies $Q/Q_0 = (r/r_w)^4$.

We distinguish dissolved tissue oxygen concentration, $[\mathrm{O}_2]^{\mathrm{tis}}$, from arterial and venous blood oxygen contents, $[\mathrm{O}_2]^{\mathrm{art}}$ and $[\mathrm{O}_2]^{\mathrm{ven}}$, which are dominated by hemoglobin-bound oxygen. Tissue concentration is defined per tissue volume and blood content per blood volume. The effective coefficient $\alpha^{\mathrm{tis}}$ converts tissue concentration to partial pressure. We assume instantaneous equilibration of oxygen partial pressure between venous blood and the well-mixed tissue compartment:

$$P_{\mathrm{O}_2}^{\mathrm{tis}} = \frac{[\mathrm{O}_2]^{\mathrm{tis}}}{\alpha^{\mathrm{tis}}}, \qquad P_{\mathrm{O}_2}^{\mathrm{ven}} = P_{\mathrm{O}_2}^{\mathrm{tis}}. \tag{S11}$$

Venous hemoglobin saturation $S^{\mathrm{ven}}$ is calculated using the Hill equation, where $P_{50}$ is the oxygen partial pressure at half-saturation and $n_H$ controls the steepness of the saturation curve. We assume that hemoglobin is fully saturated with oxygen in arterial blood and neglect dissolved oxygen in blood, so $[\mathrm{O}_2]^{\mathrm{art}} = 4[\mathrm{Hb}]$, where [Hb] is the total molar concentration of hemoglobin tetramers per blood volume. We therefore use arterial oxygen content as the oxygen-carrying capacity:

$$S^{\mathrm{ven}} = \frac{(P_{\mathrm{O}_2}^{\mathrm{ven}}/P_{50})^{n_H}}{1 + (P_{\mathrm{O}_2}^{\mathrm{ven}}/P_{50})^{n_H}}, \tag{S12}$$

$$[\mathrm{O}_2]^{\mathrm{ven}} = [\mathrm{O}_2]^{\mathrm{art}} S^{\mathrm{ven}}. \tag{S13}$$

The selected $P_{50} = 40$ mmHg is consistent with measured mouse erythrocyte oxygen affinity and its use in awake mouse brain oxygenation studies[2,3]. The Hill coefficient $n_H = 3$ is a model approximation; Lyons et al.[3] used 2.59. The coefficient $\alpha^{\mathrm{tis}} = 5.3$ $\mu$M/mmHg is an effective model conversion rather than an independently measured tissue solubility.

The tissue oxygen balance includes delivery by blood flow, oxygen consumption associated with NO production, represented by $2p_{\mathrm{NO}}$, and firing-dependent consumption, $K_f f$:

$$\boxed{\frac{d[\mathrm{O}_2]^{\mathrm{tis}}}{dt} = \frac{Q(r)}{V^{\mathrm{tis}}} \left([\mathrm{O}_2]^{\mathrm{art}} - [\mathrm{O}_2]^{\mathrm{ven}}\right) - 2p_{\mathrm{NO}} - K_f f.} \tag{S14}$$

Here $[\mathrm{O}_2]^{\mathrm{tis}}$, $[\mathrm{O}_2]^{\mathrm{art}}$, and $[\mathrm{O}_2]^{\mathrm{ven}}$ are in $\mu$M, $Q$ is in nL/ms, and $V^{\mathrm{tis}}$ is in nL. Since 1 $\mu$M = 1 fmol/nL, the supply term has units of $\mu$M/ms, as do both consumption terms.

#### S1.4 Vascular wall mechanics

Vessel radius changes according to the balance between the distending pressure force, passive wall tension, and NO-dependent active tension. Active tension is independent of radius, and the force balance has the form used in the main text:

$$P_{\mathrm{tm}} r = T^{\mathrm{pas}}\left(\frac{r}{r_0}\right) + T_0^{\mathrm{act}} \exp\left[K^{\mathrm{act}}\left(\frac{[\mathrm{NO}]}{[\mathrm{NO}]_0} - 1\right)\right] + \eta_r \frac{dr}{dt}. \tag{S15}$$

Here $P_{\mathrm{tm}}$ is the effective fixed transmural pressure and $\eta_r$ is the radial wall-viscosity coefficient. The transmural pressure is distinct from the axial pressure drop $\Delta p_{\mathrm{ax}}$, which determines flow through the vessel segment.

The constant $T_0^{\mathrm{act}}$ is resting active tension, whereas $T_{\mathrm{scale}}^{\mathrm{pas}}$ is a passive-tension prefactor. The reference resting radius $r_w$ is used for normalization and flow, whereas the unloaded wall-reference radius $r_0$ defines stretch:

$$\lambda = \frac{r}{r_0}, \qquad \lambda_0 = \frac{r_w}{r_0}. \tag{S16}$$

Passive wall tension is described by two branches with the same slope at unit stretch:

$$\boxed{T^{\mathrm{pas}}(\lambda) = \begin{cases} T_{\mathrm{scale}}^{\mathrm{pas}} \left[\exp(K^{\mathrm{pas}}(\lambda - 1)) - 1\right], & \lambda \geq 1, \\ T_{\mathrm{scale}}^{\mathrm{pas}} \dfrac{K^{\mathrm{pas}}}{3} \left(1 - \lambda^{-3}\right), & \lambda < 1. \end{cases}} \tag{S17}$$

$K^{\mathrm{pas}}$ is dimensionless. Both branches vanish at $\lambda = 1$; the factor $1/3$ ensures that their first derivatives also agree.

Active tension depends on NO concentration:

$$T^{\mathrm{act}}([\mathrm{NO}]) = T_0^{\mathrm{act}} \exp\left[K^{\mathrm{act}}\left(\frac{[\mathrm{NO}]}{[\mathrm{NO}]_0} - 1\right)\right], \tag{S18}$$

where $K^{\mathrm{act}} < 0$ is dimensionless, so increasing NO reduces active tension.

##### Equivalent formulation in terms of wall stretch

The stretch balance is

$$\boxed{\mathcal{N} \frac{d\lambda}{dt} = T_d \lambda - T^{\mathrm{pas}}(\lambda) - T^{\mathrm{act}}([\mathrm{NO}]),} \tag{S19}$$

where $T_d$ is the fixed distending-tension scale and $\mathcal{N}$ is the effective wall-viscosity coefficient. Since $r = r_0 \lambda$,

$$\frac{dr}{dt} = \frac{r_0}{\mathcal{N}} \left[T_d \frac{r}{r_0} - T^{\mathrm{pas}}\left(\frac{r}{r_0}\right) - T^{\mathrm{act}}([\mathrm{NO}])\right]. \tag{S20}$$

Because $r_0 < r_w$, the wall is stretched at rest. An increase in active tension can therefore reduce the radius below $r_w$.

The coefficients in the two formulations are related by

$$P_{\mathrm{tm}} = \frac{T_d}{r_0}, \qquad \eta_r = \frac{\mathcal{N}}{r_0}, \qquad T^{\mathrm{act}}([\mathrm{NO}]_0) = T_0^{\mathrm{act}}. \tag{S21}$$

### S2 Resting state and numerical methods

#### S2.1 Resting-state constraints

At rest, NOS and NO production balance removal, oxygen delivery balances consumption, and vascular forces balance at the resting radius. These constraints determine the dependent parameters below. Subscript 0 denotes the unstimulated resting state, except for the unloaded radius $r_0$. Upright superscripts label compartments or tension types. The resting state is

$$\left(f_0, a_0, [\mathrm{Ca}]_0, [\mathrm{NOS}]_0, [\mathrm{NO}]_0, [\mathrm{O}_2]_0^{\mathrm{tis}}, r_w\right).$$

The neuronal equilibrium is given by Eq. (S4), and Eq. (S5) then vanishes at $[\mathrm{Ca}]_0$. NOS and NO clearance are recalculated from the prescribed basal concentrations:

$$\lambda_{\mathrm{NOS}} = \frac{V_{\mathrm{NOS}}[\mathrm{Ca}]_0}{[\mathrm{NOS}]_0([\mathrm{Ca}]_0 + K_{\mathrm{Ca}})}, \tag{S22}$$

$$\lambda_{\mathrm{NO}} = \frac{p_{\mathrm{NO}}([\mathrm{NOS}]_0, [\mathrm{O}_2]_0^{\mathrm{tis}})}{[\mathrm{NO}]_0}. \tag{S23}$$

Arterial oxygen content is fixed. The remaining parameters satisfy the resting oxygen balance

$$\frac{Q(r_w)}{V^{\mathrm{tis}}}\left([\mathrm{O}_2]^{\mathrm{art}} - [\mathrm{O}_2]^{\mathrm{ven}}([\mathrm{O}_2]_0^{\mathrm{tis}})\right) = 2p_{\mathrm{NO}}^0 + K_f f_0. \tag{S24}$$

Here $p_{\mathrm{NO}}^0 = p_{\mathrm{NO}}([\mathrm{NOS}]_0, [\mathrm{O}_2]_0^{\mathrm{tis}})$ denotes NO production at rest.

We set resting active tension equal to the distending-tension scale:

$$T_0^{\mathrm{act}} = T_d. \tag{S25}$$

For the primary fit, $T_d = 1$, $\lambda_0 > 1$, and exact resting wall balance gives

$$T_{\mathrm{scale}}^{\mathrm{pas}} = \frac{T_d(\lambda_0 - 1)}{\exp[K^{\mathrm{pas}}(\lambda_0 - 1)] - 1}. \tag{S26}$$

The local stiffness margin and wall-viscosity coefficient are parameterized by

$$m = T_{\mathrm{scale}}^{\mathrm{pas}} K^{\mathrm{pas}} \exp[K^{\mathrm{pas}}(\lambda_0 - 1)] - T_d, \qquad \mathcal{N} = \tau^r m, \tag{S27}$$

At fixed basal NO, a small displacement $\delta\lambda$ obeys $\mathcal{N}\, d\delta\lambda/dt = -m\delta\lambda$. Thus $m > 0$ gives a restoring wall response, with local relaxation time $\tau^r = \mathcal{N}/m$. These constraints preserve the resting radius while allowing $r_0$ to differ from $r_w$.

#### S2.2 Numerical integration and initialization

Equations (S2)–(S3) are integrated with `scipy.integrate.solve_ivp` using adaptive RK45 (relative tolerance $10^{-7}$ and absolute tolerance $10^{-9}$) and evaluated on a uniform output grid. To resolve the firing dynamics, the maximum internal RK45 step is limited to $\min(10\,dt, \tau_f/4)$, where $dt$ is the output-grid spacing. The resulting firing-rate trajectory is then passed to the calcium equation, which is advanced by forward Euler. NOS, NO, tissue oxygen, and radius are advanced together by forward Euler on the same time grid. Calcium and the four vascular states are clipped at zero after each Euler update, and any nonfinite state terminates the simulation as invalid. This integration scheme was used for coupled calibration and the reported simulations.

Periodic-stimulus simulations begin with 10 s of zero input, starting from the prescribed resting state. Simulations driven by recorded activity begin with 10 s at the baseline firing rate associated with the input mapping (Section S6). The coupled calibration used $dt = 0.25$ ms; subsequent parameter sweeps and simulations driven by recorded activity used $dt = 0.1$ ms. Selected calibration, frequency, and wall conditions were repeated at $dt = 0.05$ ms. Trajectories were downsampled for display only after integration.

#### S2.3 Numerical verification

Time-step sensitivity was assessed by repeating the simulations listed in Table S1 with steps of 0.1 and 0.05 ms. Peak dilation differed by less than 0.0031 percentage points, minimum tissue oxygen by less than 0.085 $\mu$M, and response timing by less than 0.5 ms. All listed simulations retained the same classification under the numerical and physiological screening criteria in Section S4. Simulations driven by recorded neuronal activity were not included in the 0.05-ms comparisons. The available outputs do not record how often negative values were set to zero.

| Analysis | Condition | $\lvert\Delta D_{\max}\rvert$ (pp) | $\lvert\Delta[\mathrm{O}_2]^{\mathrm{tis}}_{\min}\rvert$ ($\mu$M) | Largest timing difference (ms) |
|---|---|---:|---:|---:|
| Calibration | 4 Hz, 5 s | 0.00307 | 0.0846 | 0.15 |
| Frequency | 5 Hz, 5 s | 0.00189 | 0.0768 | 0.15 |
| Frequency | 16 Hz, 5 s | 0.00192 | 0.00437 | 0.45 |
| Wall | control, 4 Hz | 0.00307 | 0.0846 | 0.15 |

**Table S1.** Time-step comparisons between $dt = 0.1$ and 0.05 ms. Absolute differences are reported for peak dilation in percentage points (pp), minimum tissue oxygen, and the largest timing difference among the recorded summary metrics. All conditions retained the same validity classification. The recorded-input simulations were not included in this comparison.

### S3 Parameter estimation

#### S3.1 Neuronal data and fitting objective

The neuronal parameters were fitted independently to digitized data from Fig. 1c–e of Kheradpezhouh et al.[1]. These panels show responses from the illustrated layer-5 pyramidal neuron recorded in anesthetized rat barrel cortex. The targets and their error bars are repeated-trial summaries for that neuron, not an across-neuron population average. Independent 3-s trains of 20-ms pulses at 2, 4, 8, 16, and 32 Hz began from the zero-input equilibrium. The fitting targets comprised 12 first-response bins from Fig. 1c, six spontaneous/periodic train-mean values from Fig. 1d, and 181 cumulative-response points from Fig. 1e.

For the first-response target, a fixed 7-ms sensory latency was removed because the two-state model does not represent axonal or synaptic conduction; four 7-ms bins at each of 2, 4, and 8 Hz entered the loss with an uncertainty of 20 spikes/s. The 8-Hz irregular-stimulation condition in Fig. 1d was excluded from the fit to periodic stimulation. For Fig. 1e, the first point at every frequency was excluded because it equals one by definition. If $R_j$ is the mean absolute firing rate during the $j$th interpulse interval, the fitted cumulative-average observable is

$$C_n = \frac{n^{-1}\sum_{j=1}^{n} R_j}{R_1}. \tag{S28}$$

The three source panels each contributed one third of the data-residual weight, and Fig. 1e was additionally balanced across frequencies. The Fig. 1d scale used the reported SEM with a 0.08-Hz floor; Fig. 1e used the largest of SEM, digitization uncertainty, and 0.02. Bounded least squares used the soft-L1 loss, $\rho(u) = 2(\sqrt{1+u^2} - 1)$, and regularization toward the centers of the search bounds. For $p$ normalized search coordinates $\theta_j$, the regularization residuals were $\sqrt{0.5/p}(\theta_j - 0.5)$.

#### S3.2 Neuronal parameter search and selection

The maximum recurrent gain, $g_{\max}^{\mathrm{rec}} = w f_{\max}/4$, was fixed successively at 0.05, 0.10, 0.20, 0.40, 0.60, and 0.80. Two selection criteria were compared. Both required a decline in mean response from 8 to 16 to 32 Hz and a decrease in the end-of-train cumulative-average response across 2, 4, 8, 16, and 32 Hz. One allowed the mean response to peak at either 4 or 8 Hz; the other required a peak strictly at 4 Hz.

For each gain and criterion, starting parameter sets were selected from a scrambled Sobol design and refined by bounded least squares (Table S2). Candidates within 10% of the minimum objective were evaluated under 512 seeded, simultaneous $\pm 10\%$ parameter perturbations. The robustness criterion required the nominal response and at least 90% of perturbed responses to satisfy the structural selection criterion.

| Setting | Value |
| --- | --- |
| Scrambled Sobol design | 1,024 samples; master seed 20260712 |
| Initial refinement | Six separated starting sets per gain and criterion; 1-ms time step; at most 220 evaluations |
| Second refinement | Best two fits; 0.25-ms time step; at most 400 evaluations |

**Table S2.** Numerical settings for the neuronal parameter search.

A second search at gain 0.10 compared lower bounds of 2, 1, 0.5, and 0.25 ms for $\tau_f$. The selected parameter set had $\tau_f = 0.907$ ms. The strict 4-Hz-maximum criterion was not robust to parameter perturbations, whereas the broader 4–8-Hz maximum and high-frequency decline were retained. Figure S1 shows the fitted mean firing rates and cumulative-average adaptation.

#### S3.3 Vascular data and fitting objective

The fitted neuronal parameters were held fixed while biochemical and wall parameters were calibrated to columns D/E of Supplementary Data 14 from Chow et al.[4]: the normalized-radius trace for the $\mathrm{Cav1}^{-/-}$; $\mathrm{eNOS}^{+/+}$ condition during 4-Hz, 5-s whisker stimulation. This condition removes the caveolae-dependent component while retaining eNOS. The resulting calibration represents effective NO-mediated signaling without isolating a single cellular NOS source.

The vascular fit used 12 positive parameters or parameter combinations, including the magnitude $-K^{\mathrm{act}}$ of the negative NO-sensitivity coefficient, optimized on a logarithmic scale (Table S3). Resting-state constraints were imposed using Eqs. (S22)–(S27). The objective was the whole-window root-mean-square error (RMSE) in normalized radius, subject to the physiological bounds in Section S4 and the required onset sequence: tissue oxygen decrease, reduced NO production, decreased NO and increased active tension, followed by a radius minimum. This sequence was a model-selection constraint; agreement with the radius trace alone does not uniquely identify the mechanism.

The fitted calcium gain is $G_{\mathrm{Ca}} = \alpha_{\mathrm{Ca}} \tau_{\mathrm{Ca}}$, expressed in nM/Hz, and the clearance times satisfy $\tau_{\mathrm{NOS}} = 1/\lambda_{\mathrm{NOS}}$ and $\tau_{\mathrm{NO}} = 1/\lambda_{\mathrm{NO}}$. The fitted wall quantities are resting stretch $\lambda_0$, local relaxation time $\tau^r$, passive stiffness parameter $K^{\text{pas}}$, and NO sensitivity $K^{\text{act}}$. The remaining coefficients follow from these quantities and the resting-state constraints.

#### S3.4 Vascular parameter search and selection

The final search evaluated 1,536 starting points and retained 32 Sobol candidates for bounded least-squares refinement. Each refinement reached the recorded limit of 80 evaluations. One additional fit used differential evolution followed by least-squares refinement. Fits were reranked using a 0.25-ms time step, and subsequent simulations used 0.1 ms. The original final-stage command line and random seed were not recorded and are unavailable.

| Parameter or combination | Search bounds | Selected value | Status |
| --- | --- | --- | --- |
| $\lambda_0 = r_w/r_0$ | 1.002–1.12 | 1.107 | fitted |
| $\tau^r$ (ms) | 20–5,000 | 423.1 | fitted |
| $K^{\text{pas}}$ | 1–50 | 13.01 | fitted |
| $K^{\text{act}}$ | $-10$ to $-0.05$ | $-9.807$ | fitted, near lower bound |
| $\tau_{\text{Ca}}$ (ms) | 10–2,000 | 824.0 | fitted |
| $G_{\text{Ca}}$ (nM/Hz) | 0.001–100 | 0.3553 | fitted |
| $\tau_{\text{NOS}}$ (ms) | 100–5,000 | 857.1 | fitted |
| $\tau_{\text{NO}}$ (ms) | 0.25–1,500 | 0.250 | fitted, lower bound |
| $K_f$ | $10^{-4}$–0.03 | 0.00876 | fitted |
| $K_{\text{O}_2}$ ($\mu$M) | 1–500 | 4.483 | fitted |
| $K_{\text{Ca}}$ (nM) | 5–300 | 299.9 | fitted, near upper bound |
| $[\text{O}_2]_0^{\text{tis}}$ ($\mu$M) | 100–250 | 180.1 | fitted |

**Table S3.** Parameters used in vascular fitting, search bounds, selected values, and proximity to bounds. Other coefficients were derived from the resting-state constraints. Full-precision values are provided in the parameter file.

#### S3.5 Reference parameter set and alternative fit

The reference parameter set gives a whole-window normalized-radius RMSE of 0.00305 for the control protocol at $dt = 0.1$ ms. A separately fitted parameter set without initial constriction was retained for sensitivity analysis. Although it also fits the calibration trace, it predicts a delayed post-stimulus constriction of approximately $-6.6\%$ after a 20-Hz, 5-s train and was not used for the main stimulus and vascular analyses. This alternative fit is distinct from the intervention that removes oxygen dependence from NO production (Section S4.5).

The fitted NO-clearance time is 0.25 ms, at the lower search bound, whereas the calcium and NOS time constants are approximately 824 and 857 ms. The slower NO waveform therefore reflects upstream calcium/NOS dynamics and oxygen feedback. The lower-bound estimate should not be interpreted as an independently measured physiological clearance time.

#### S3.6 Parameter values

Tables S4–S7 report the reference parameter set. Fixed physical quantities set a representative vessel and tissue scale and were not measured in the normalized-radius calibration dataset.

| **Symbol** | **Meaning** | **Value** | **Units** | **Source** |
|---|---|---|---|---|
| *Neuronal and adaptation* | | | | |
| $\tau_f$ | Firing-rate time constant | 0.907 | ms | neuronal fit |
| $\tau_a$ | Adaptation time constant | 418.4 | ms | neuronal fit |
| $w$ | Recurrent-excitation weight | 0.00220 | drive/Hz | neuronal fit |
| $b$ | Adaptation feedback strength | 19.31 | drive | neuronal fit |
| $I_{\mathrm{amp}}$ | Pulse amplitude | 7.192 | drive | neuronal fit |
| $x_{\mathrm{th}}$ | Firing sigmoid offset | 3.917 | drive | neuronal fit |
| $f_{\mathrm{max}}$ | Maximum firing rate | 181.6 | Hz | neuronal fit |
| $f_{\mathrm{th}}$ | Adaptation threshold | 0.544 | Hz | neuronal fit |
| $k$ | Adaptation sigmoid slope | 4.687 | $\mathrm{Hz}^{-1}$ | neuronal fit |
| $f_0$ | Zero-input firing rate | 0.182 | Hz | derived |
| $a_0$ | Zero-input adaptation | 0.155 | 1 | derived |

**Table S4.** Fitted neuronal parameters and resting-state values.

| **Symbol** | **Meaning** | **Value** | **Units** | **Source** |
|---|---|---|---|---|
| *Calcium, NOS, and NO* | | | | |
| $\tau_{\mathrm{Ca}}$ | Calcium clearance time | 824.0 | ms | vascular fit |
| $\alpha_{\mathrm{Ca}}$ | Calcium gain | $4.312 \times 10^{-4}$ | nM/(Hz ms) | derived |
| $[\mathrm{Ca}]_0$ | Basal effective calcium | 75 | nM | assumed |
| $V_{\mathrm{NOS}}$ | Maximum NOS activation rate | 0.09173 | NOS unit/ms | derived |
| $K_{\mathrm{Ca}}$ | Calcium half-activation level | 299.9 | nM | fitted; near bound |
| $[\mathrm{NOS}]_0$ | Basal effective NOS activity | 15.73 | NOS unit | fixed scale |
| $\tau_{\mathrm{NOS}}$ | NOS recruitment time | 857.1 | ms | vascular fit |
| $\lambda_{\mathrm{NOS}}$ | NOS clearance rate | 0.001167 | $\mathrm{ms}^{-1}$ | resting balance |
| $V_{\mathrm{max}}$ | NO production scale | 0.003643 | $\mu$M/(ms NOS unit) | derived |
| $K_{\mathrm{O_2}}$ | NO-production half-saturation | 4.483 | $\mu$M | vascular fit |
| $[\mathrm{NO}]_0$ | Basal NO concentration | 0.01398 | $\mu$M | derived |
| $\tau_{\mathrm{NO}}$ | NO clearance time | 0.250 | ms | fitted; at bound |
| $\lambda_{\mathrm{NO}}$ | NO clearance rate | 4.000 | $\mathrm{ms}^{-1}$ | resting balance |

**Table S5.** Calcium, effective NOS, and NO parameters. Calcium is expressed in nM, with an assumed resting concentration of 75 nM. NOS activity uses its own model-specific scale. Clearance rates are the reciprocals of the corresponding time constants. Basal NOS activity is held fixed during vascular fitting. Bound positions are given in Table S3.

| **Symbol** | **Meaning** | **Value** | **Units** | **Source** |
|---|---|---|---|---|
| *Oxygen and physical flow* | | | | |
| $[\mathrm{O}_2]_0^{\mathrm{tis}}$ | Basal tissue oxygen | 180.1 | $\mu$M | vascular fit |
| $K_f$ | Firing-dependent oxygen demand | 0.00876 | $\mu$M/(Hz ms) | vascular fit |
| $[\mathrm{O}_2]^{\mathrm{art}}$ | Arterial oxygen content | 8000 | $\mu$M | fixed |
| $\alpha^{\mathrm{tis}}$ | Oxygen conversion coefficient | 5.3 | $\mu$M/mmHg | fixed |
| $P_{50}$ | Half-saturation pressure | 40 | mmHg | fixed; literature |
| $n_H$ | Hill coefficient | 3 | 1 | fixed |
| $V^{\mathrm{tis}}$ | Well-mixed tissue volume | 150 | nL | fixed |
| $\Delta p_{\mathrm{ax}}$ | Segment pressure drop | 0.6 | mmHg | fixed |
| $L$ | Segment length | 200 | $\mu$m | fixed |
| $\mu$ | Apparent blood viscosity | 3.0 | mPa s | fixed |
| $r_w$ | Reference resting radius | 16 | $\mu$m | chosen scale |
| $Q_0$ | Resting volumetric flow | 3.431 | nL/s | derived |

**Table S6.** Oxygen-transport and physical-flow parameters. The fixed values set a representative vessel and tissue scale and were not measured in the radius-fitting dataset. The value of $P_{50}$ is supported by Uchida et al.[2], Lyons et al.[3]; $n_H$ and $\alpha^{\mathrm{tis}}$ are model approximations.

| **Symbol** | **Meaning** | **Value** | **Units** | **Source** |
|---|---|---|---|---|
| *Vascular mechanics* | | | | |
| $r_0$ | Unloaded wall-reference radius | 14.45 | $\mu$m | derived |
| $\lambda_0$ | Resting stretch $r_w/r_0$ | 1.107 | 1 | vascular fit |
| $T_d$ | Distending-tension scale | 1 | tension unit | fixed scale |
| $\tau^r$ | Local radius-response time | 423.1 | ms | vascular fit |
| $\mathcal{N}$ | Wall-viscosity coefficient | 360.4 | tension unit ms | derived |
| $K^{\mathrm{act}}$ | Signed NO sensitivity | $-9.807$ | 1 | fitted; near bound |
| $T_{\mathrm{scale}}^{\mathrm{pas}}$ | Passive-tension prefactor | 0.03540 | tension unit | resting balance |
| $K^{\mathrm{pas}}$ | Passive stretch exponent | 13.01 | 1 | vascular fit |
| $T_0^{\mathrm{act}}$ | Resting active tension | 1 | tension unit | resting balance |

**Table S7.** Vascular wall parameters. The reference value $T_d = 1$ sets the unit of tension; only tension ratios and the tension-to-viscosity ratio affect the radius equation.

### S4 Controlled stimulation and mechanistic analyses

#### S4.1 Pulse trains and reference stimulus

The reference protocol uses 20-ms pulses of amplitude $I_{\text{amp}} = 7.192$ at 4 Hz, applied from 3 to 8 s. All controlled-stimulus simulations use an 18-s window.

For pulse frequency $\phi$, pulse width $d$, stimulus onset $t_s$, and finite train duration $T_{\text{stim}}$, let $P = 1000/\phi$ and $N = \lceil T_{\text{stim}}/P \rceil$. Then

$$I(t) = \begin{cases} I_{\text{amp}}, & t_s + nP \leq t < \min(t_s + nP + d, t_s + T_{\text{stim}}), \\ 0, & \text{otherwise}, \end{cases} \qquad n = 0, \ldots, N - 1 \tag{S29}$$

with $\phi$ in Hz and all times in ms. Pulse onset times are calculated from the exact period before assignment to the numerical grid, avoiding cumulative rounding of the period. The final pulse is truncated if its nominal width extends beyond $t_s + T_{\text{stim}}$.

#### S4.2 Frequency and duration protocols

All controlled-stimulus analyses use the reference parameter set, a 3-s stimulus onset, and 20-ms pulses. At fixed duration, frequencies range from 2 to 48 Hz in 2-Hz increments. The frequency–duration grid includes durations from 0.5 to 6 s in 0.5-s increments; the plotted heatmaps show frequencies through 40 Hz. At 2, 4, 8, and 16 Hz, the duration series extends to 10 s. A finer frequency grid from 2 to 12 Hz in 1-Hz increments resolves the region of maximum dilation.

#### S4.3 Response measures and exclusion criteria

Peak dilation is

$$D_{\max} = \max_{t \geq t_s} 100 \left( \frac{r(t)}{r_w} - 1 \right). \tag{S30}$$

For the duration analysis, the extended 10-s response at each frequency is used as the within-frequency reference. At 4 Hz, the first sampled duration for which $D_{\max}$ reaches 95% of the 10-s value is 4.5 s. The cumulative-flow panel uses the signed, baseline-normalized quantity

$$A_Q = \int_{t_s}^{18\,\text{s}} 100 \left( \frac{Q(t)}{\overline{Q}_0} - 1 \right) dt, \tag{S31}$$

where $\overline{Q}_0$ is the mean flow from 2.5 to 3 s in the control trace. The integrand is a percentage and time is integrated in seconds, giving units of % s. Both positive and negative deviations from baseline are included.

Simulations were excluded if any stored state was nonfinite or radius was nonpositive. The prescribed physiological bounds additionally required tissue oxygen to remain within 50–400 $\mu$M and $r/r_w$ within 0.75–1.35. Simulations outside these bounds were excluded from response-map color scaling and interpretation.

#### S4.4 Duration saturation and frequency mechanism

Figure S4 follows the internal states as stimulus duration increases. Figure S5 compares neuronal, biochemical, and vascular responses to 5- and 16-Hz stimulation. Both conditions use the same 5-s duration, pulse width, and input amplitude; only pulse frequency changes. State trajectories are shown without smoothing except for the 100-ms display average applied to the pulse-resolved oxygen-flux terms.

##### S4.5 Removing oxygen dependence from NO production

To examine the contribution of oxygen-dependent NO production to initial constriction, we held the oxygen-dependent factor at its resting value. The resulting production rate was

$$p_{\mathrm{NO}}^{\mathrm{fixed}} = [\mathrm{NOS}]V_{\max}\frac{[\mathrm{O}_2]_0^{\mathrm{tis}}}{[\mathrm{O}_2]_0^{\mathrm{tis}} + K_{\mathrm{O}_2}}.$$

This expression replaces $p_{\mathrm{NO}}$ in both the NO equation and the NO-associated oxygen-consumption term. It preserves basal production while allowing NOS activity and tissue oxygen to vary. The neuronal input and other equations were unchanged. Figure S3 compares this intervention with the reference model.

In the reference model, the initial increase in firing-dependent oxygen consumption can reduce NO production before NOS activity rises. The resulting transient reduction in NO increases active tension and produces initial constriction. Holding the oxygen-dependent factor fixed removes this initial constriction. This mechanism does not represent a dedicated vasoconstrictive pathway, and the intervention differs from the independently fitted parameter set without initial constriction described in Section S3.

#### S5 Vascular stiffness and NO sensitivity

##### S5.1 Preserving resting radius and relaxation time

We varied passive stiffness and NO sensitivity while preserving the resting radius and local wall relaxation time. Passive stiffness is varied through the stretch exponent $K^{\mathrm{pas}}$, while the negative NO-sensitivity coefficient is the local logarithmic active-tension sensitivity at baseline,

$$K^{\mathrm{act}} = \left.\frac{\partial \ln T^{\mathrm{act}}}{\partial \ln[\mathrm{NO}]}\right|_0. \tag{S32}$$

For each candidate $K^{\mathrm{pas}}$, the passive-tension scale is recomputed from Eq. (S26), so the reference resting radius remains exactly 16 $\mu$m. With $\delta = \lambda_0 - 1$, the local restoring-stiffness margin is

$$m(K^{\mathrm{pas}}) = T_{\mathrm{scale}}^{\mathrm{pas}} K^{\mathrm{pas}} \exp(K^{\mathrm{pas}}\delta) - T_d. \tag{S33}$$

Only parameter combinations with $m > 0$ were accepted. To separate wall stiffness from response speed, the wall-viscosity coefficient is set to $\mathcal{N} = \tau_0^r m$, holding the local wall time constant at its baseline value $\tau_0^r$. The dimensionless coefficient $K^{\mathrm{act}}$ is varied directly while $T_0^{\mathrm{act}}$ and $[\mathrm{NO}]_0$ remain fixed. Stronger NO responsiveness corresponds to a larger magnitude of this negative sensitivity. The numerical implementation uses the positive magnitude $-K^{\mathrm{act}}$ as its active-tension parameter. Neuronal, biochemical, oxygen-transport, and geometric parameters are otherwise unchanged.

##### S5.2 Parameter ranges and equal-response contour

The parameter grid uses $K^{\mathrm{pas}}/K_0^{\mathrm{pas}}$ = 0.5–1.6 and $K^{\mathrm{act}}/K_0^{\mathrm{act}}$ = 0.4–1.8, each at increments of 0.1. Each parameter combination receives the 4-Hz, 5-s control protocol. The exclusion criteria are those in Section S4. The contour of parameter combinations giving the reference peak dilation is found separately at each sampled $K^{\mathrm{pas}}$ by linear interpolation between neighboring valid $K^{\mathrm{act}}$ values whose peak dilations bracket the control response. Interpolation does not cross or include excluded parameter combinations.

### S6 Simulations driven by recorded neuronal activity

#### S6.1 Allen data selection and preprocessing

Allen Visual Coding Neuropixels data were accessed with AllenSDK[5,6]. Among wild-type Brain Observatory 1.1 sessions, we selected the session with the largest number of primary visual cortex (VISp) units passing all three filters: interspike-interval (ISI) violations $< 0.5$, amplitude cutoff $< 0.1$, and presence ratio $> 0.9$. Session 732592105 retained 112 units. Spikes were counted in 10-ms bins, divided by the number of retained units and the bin duration to give Hz per neuron, and smoothed with a Gaussian kernel of 20-ms standard deviation.

#### S6.2 Baseline adjustment and initialization

The recording contains two continuous blocks of ten 30-s *natural_movie_one* repeats. The mean spontaneous firing rate was calculated from two duration-matched gray-screen intervals:

$$\bar{f}_{\text{spont}} = \text{mean}\{f_{\text{source}}(t) : t \text{ in either spontaneous interval}\}. \tag{S34}$$

Recorded firing rates were adjusted by subtracting the mean spontaneous rate and adding the resting firing rate of the model. Values were then clipped to the interval from zero to $f_{\text{max}}$:

$$f_{\text{model}}(t) = \text{clip}\left[f_0 + f_{\text{source}}(t) - \bar{f}_{\text{spont}}, 0, f_{\text{max}}\right]. \tag{S35}$$

The adjusted 10-ms trace was linearly interpolated onto the 0.1-ms simulation grid. It bypassed the firing-rate and adaptation equations and directly drove calcium dynamics and firing-dependent oxygen consumption. The remaining downstream equations were unchanged.

Two controls were included. The raw-rate control used $f_{\text{source}}(t)$ without baseline adjustment, subject to the same limits of zero and $f_{\text{max}}$. Constant-mean controls replaced each mapped trace with its temporal mean. The adjusted-rate and raw-rate simulations were initialized for 10 s at $f_0$ and $\bar{f}_{\text{spont}}$, respectively; constant-mean controls were initialized at their corresponding mean input.

Table S8 summarizes the input adjustment. Between 23 and 28% of the 10-ms bins in the adjusted traces were clipped at zero. The adjusted-rate simulations began after initialization at radius 16.0 $\mu$m and tissue oxygen 180.2 $\mu$M; the corresponding raw-rate values were 17.1 $\mu$m and 162.2 $\mu$M. Relative dilation was normalized by the radius after initialization for each mapping. Comparisons of absolute radius are therefore needed to distinguish differences in baseline state from differences in modulation about that state.

| Block | Input mapping | Recorded mean (Hz/unit) | Model-input mean (Hz) | Bins clipped at zero (%) |
|---|---|---:|---:|---:|
| 1 | Baseline-adjusted | 7.630 | 2.563 | 28.0 |
| 1 | Raw rate | 7.630 | 7.630 | 0.0 |
| 2 | Baseline-adjusted | 7.672 | 2.517 | 22.9 |
| 2 | Raw rate | 7.672 | 7.672 | 0.0 |

**Table S8.** Recorded firing rates and model inputs. The mean spontaneous rate used for baseline adjustment was 5.830 Hz/unit. Each block contained ten movie repeats; the first was excluded from correlation and spectral analyses, leaving nine repeats per block and 18 in total. Figure S6 shows two retained repeats without averaging. Baseline vascular states and radius normalization are described in the text.

##### S6.3 Temporal correlations

The first repeat of each movie block is excluded to avoid the block-onset transient, leaving 18 repeated presentations from one recording session. Modeled outputs are stored for analysis at 10-ms spacing. For each repeat, the mapped firing input $x$ and response $y$ define the normalized cross-correlation

$$C_{yx}(\ell) = \frac{\sum_t [y(t+\ell) - \bar{y}][x(t) - \bar{x}]}{\|y - \bar{y}\|_2 \, \|x - \bar{x}\|_2}. \tag{S36}$$

Cross-correlations were computed by FFT convolution and evaluated over $-6 \leq \ell \leq 6$ s. At each lag, the numerator uses the overlapping samples; the denominator uses the norms of the full mean-centered traces. Positive lag indicates that the modeled response follows firing. Figure 5D shows the mean across the 18 repeats and pointwise intervals given by the mean $\pm 1.96 s(\ell)/\sqrt{18}$, where $s(\ell)$ is the sample standard deviation across repeats. These intervals describe variation among repeated presentations within one session, not biological or parameter uncertainty. Markers identify the minimum oxygen correlation, maximum dilation correlation, and maximum oxygen correlation at positive lags. The reported lags describe responses to the recorded input.

##### S6.4 Spectral analysis

For each repeat, firing-rate and dilation power spectra were estimated using a periodogram after subtracting the mean. Each spectrum was normalized by its integrated power from 0.1 to 20 Hz before averaging. Figure 5E shows the mean and SEM across repeats. The fraction above 1 Hz was calculated as the integral of the mean normalized spectrum from 1 to 20 Hz divided by its integral from 0.1 to 20 Hz. Power above 1 Hz accounted for 63.2% of firing-rate power and 0.8% of dilation power within the analyzed frequency band. No simultaneous vascular or tissue-oxygen recordings were available; the vascular and oxygen trajectories are model predictions.

##### S6.5 Intermediate model variables

Figure S7 shows the intermediate variables during the first 60 s of the continuous simulation. Active and passive tensions and the distending force term were calculated from the recorded model NO and radius trajectories using Eqs. (S17), (S18), and (S19). Calcium and NOS are shown as percentage changes from rest. Slow NO variation reflects upstream calcium/NOS dynamics and oxygen feedback, as discussed in Section S3.

### Supplementary figures

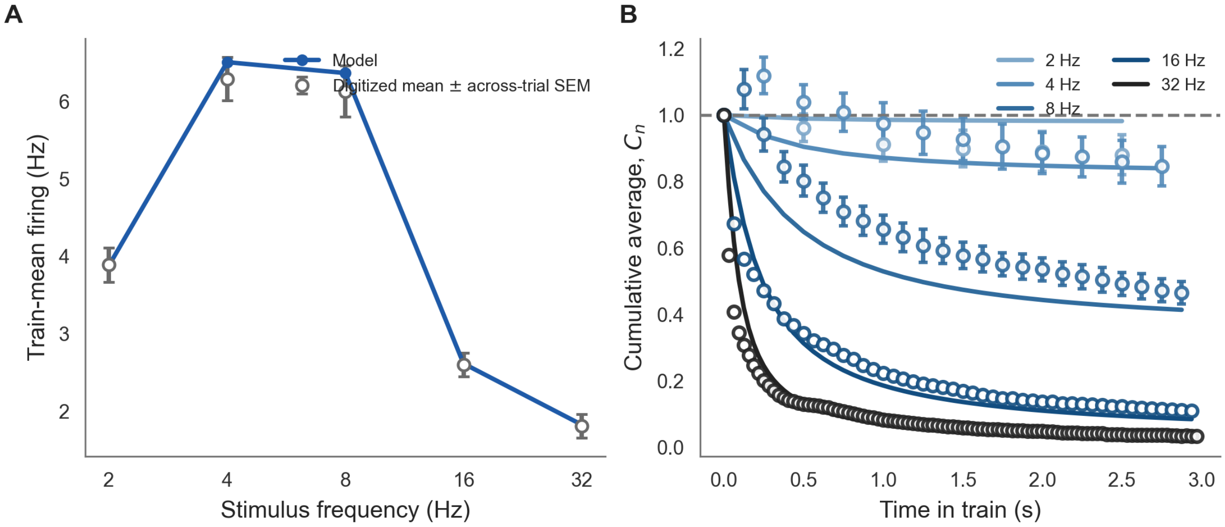


**Figure S1. Neuronal parameter estimation.** Targets were digitized from the illustrated layer-5 pyramidal neuron in anesthetized rat barrel cortex in Fig. 1 of Kheradpezhouh et al.[1]; error bars are across-trial SEM for that neuron, not across-neuron uncertainty. **A**, Experimental and modeled train-mean firing across stimulus frequency. **B**, Normalized cumulative-average response $C_n$ within 3-s trains. The fit captures the broad frequency dependence and adaptation ordering.

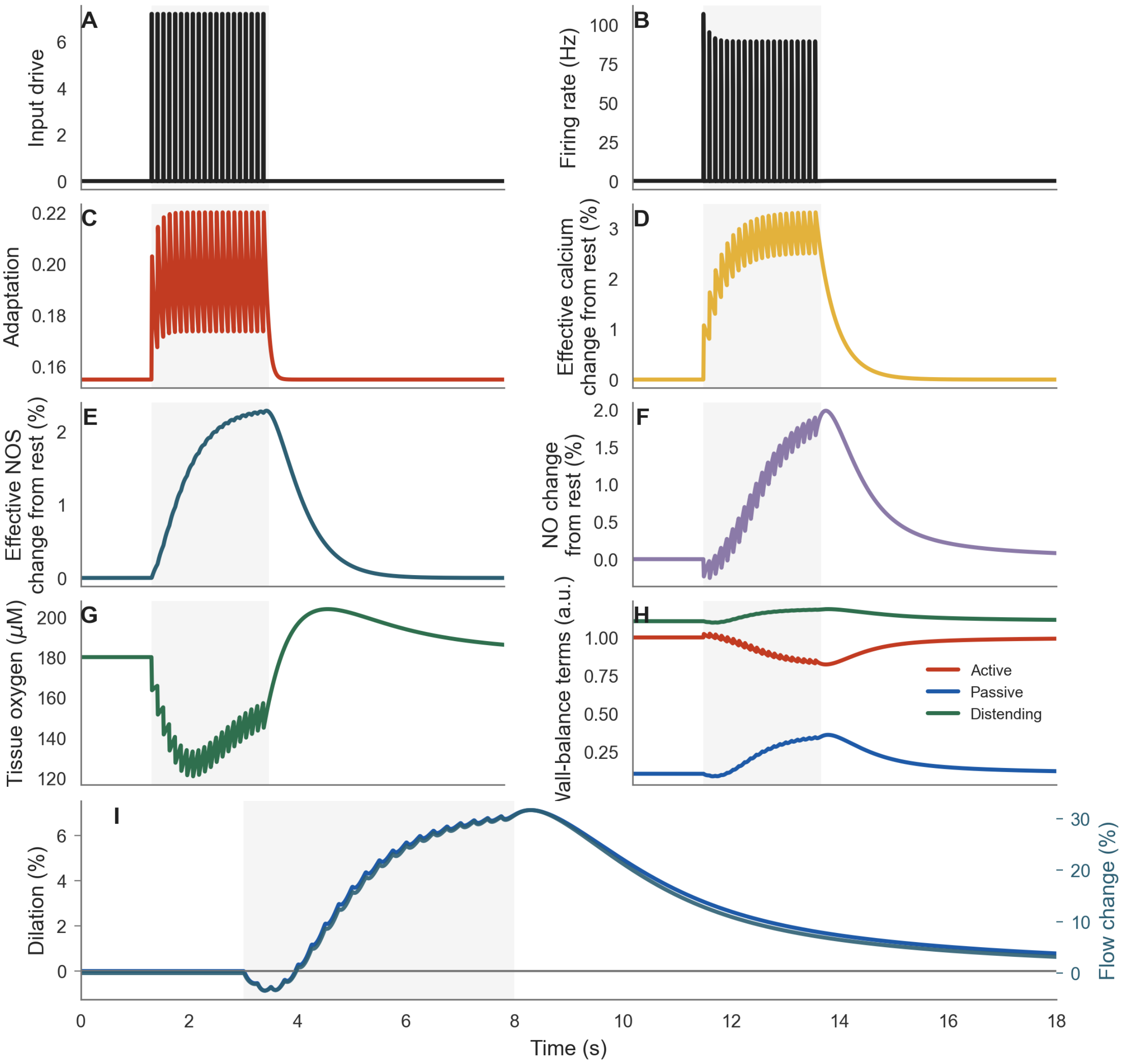


**Figure S2. Model response to 4-Hz, 5-s stimulation.** State trajectories for the reference 4-Hz, 5-s stimulus: **A**, input drive; **B**, firing rate; **C**, adaptation; **D**, effective calcium change from rest; **E**, effective NOS change from rest; **F**, NO change from rest; **G**, tissue oxygen; **H**, active and passive wall tensions and the distending force term; and **I**, vessel dilation and flow change. Pale shading marks stimulation.

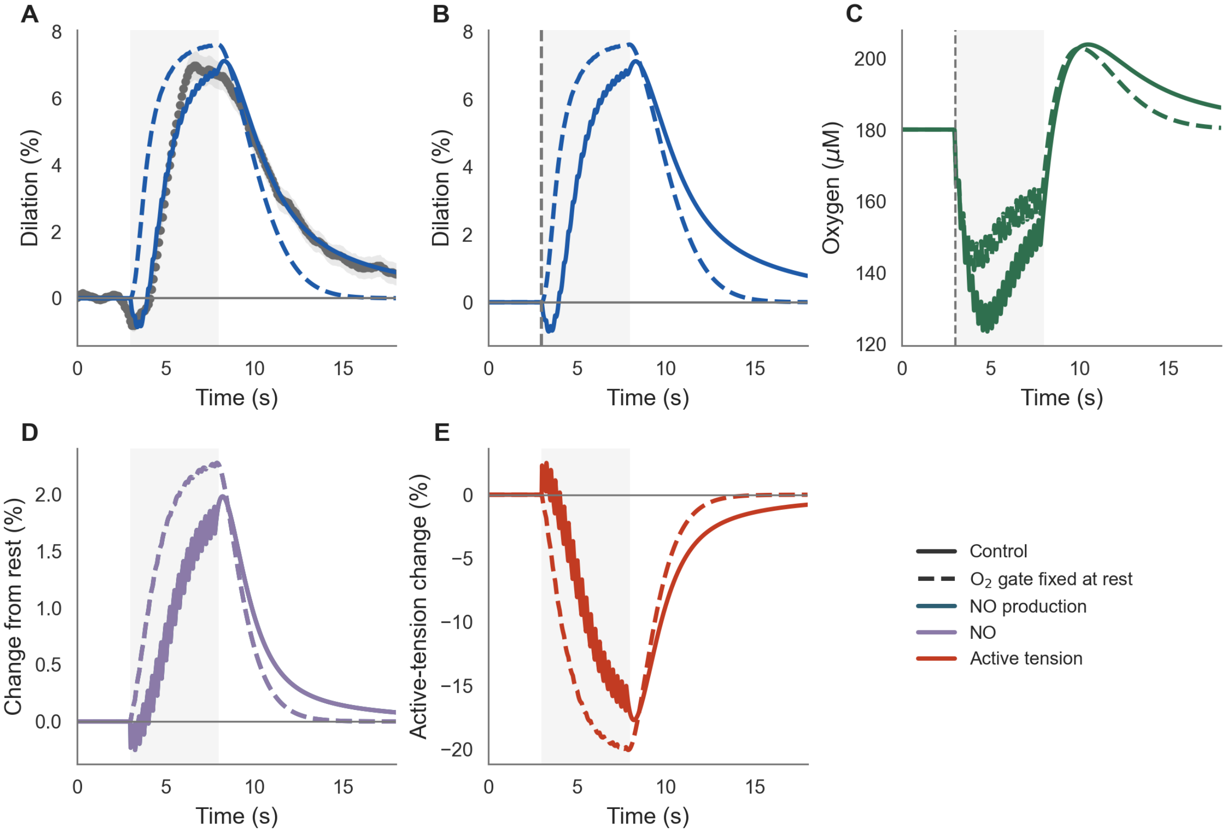


**Figure S3. Effect of oxygen-dependent NO production on initial constriction.** The reference model is compared with a simulation in which the oxygen-dependent factor in NO production, $[\mathrm{O}_2]^{\mathrm{tis}}/([\mathrm{O}_2]^{\mathrm{tis}}+K_{\mathrm{O}_2})$, is fixed at its resting value while basal production is preserved. All panels show the full 0–18-s interval; shading marks stimulation from 3 to 8 s. **A**, Dilation responses with the experimental mean ± SEM. **B**, Simulated dilation responses. **C**, Tissue oxygen in the reference model and with the oxygen-dependent factor fixed, shown after a centered 100-ms moving average for display. **D**, Changes in NO production and NO concentration; their near-overlap reflects the fitted 0.25-ms NO-clearance time. **E**, Active-tension change. Holding this factor fixed removes the modeled onset constriction without changing the neuronal input or making tissue oxygen constant. This intervention is distinct from the separately fitted parameter set without initial constriction.

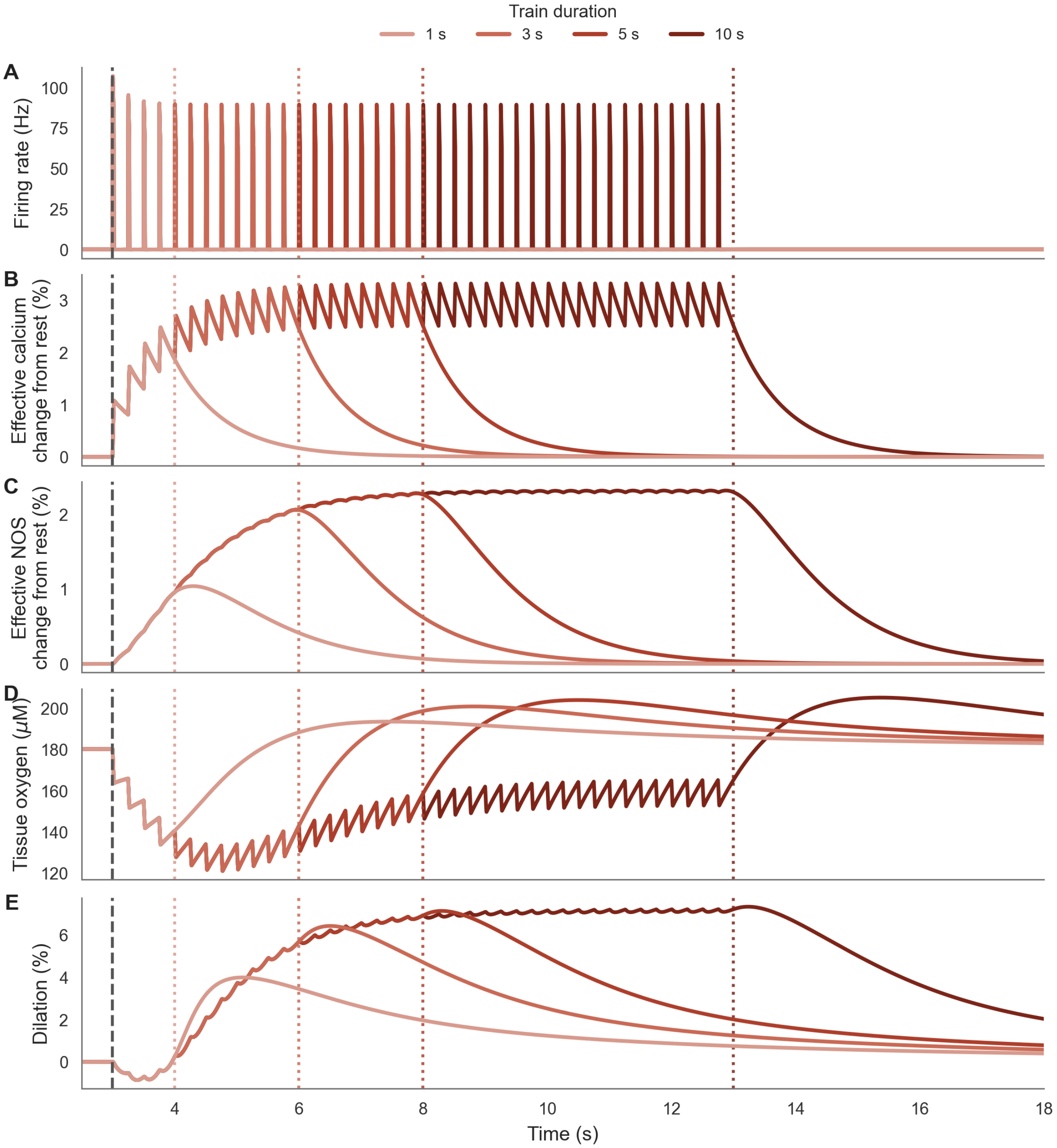


**Figure S4. Dependence of model responses on stimulus duration.** State trajectories for 1-, 3-, 5-, and 10-s stimulus trains at 4 Hz: **A**, firing rate; **B**, effective calcium change from rest; **C**, effective NOS change from rest; **D**, tissue oxygen; and **E**, dilation. The common dashed line marks stimulus onset, and color-matched dotted lines mark each train offset. Once the fixed-frequency pathway approaches its sustained response, longer trains mainly prolong dilation rather than increasing its peak in proportion to duration.

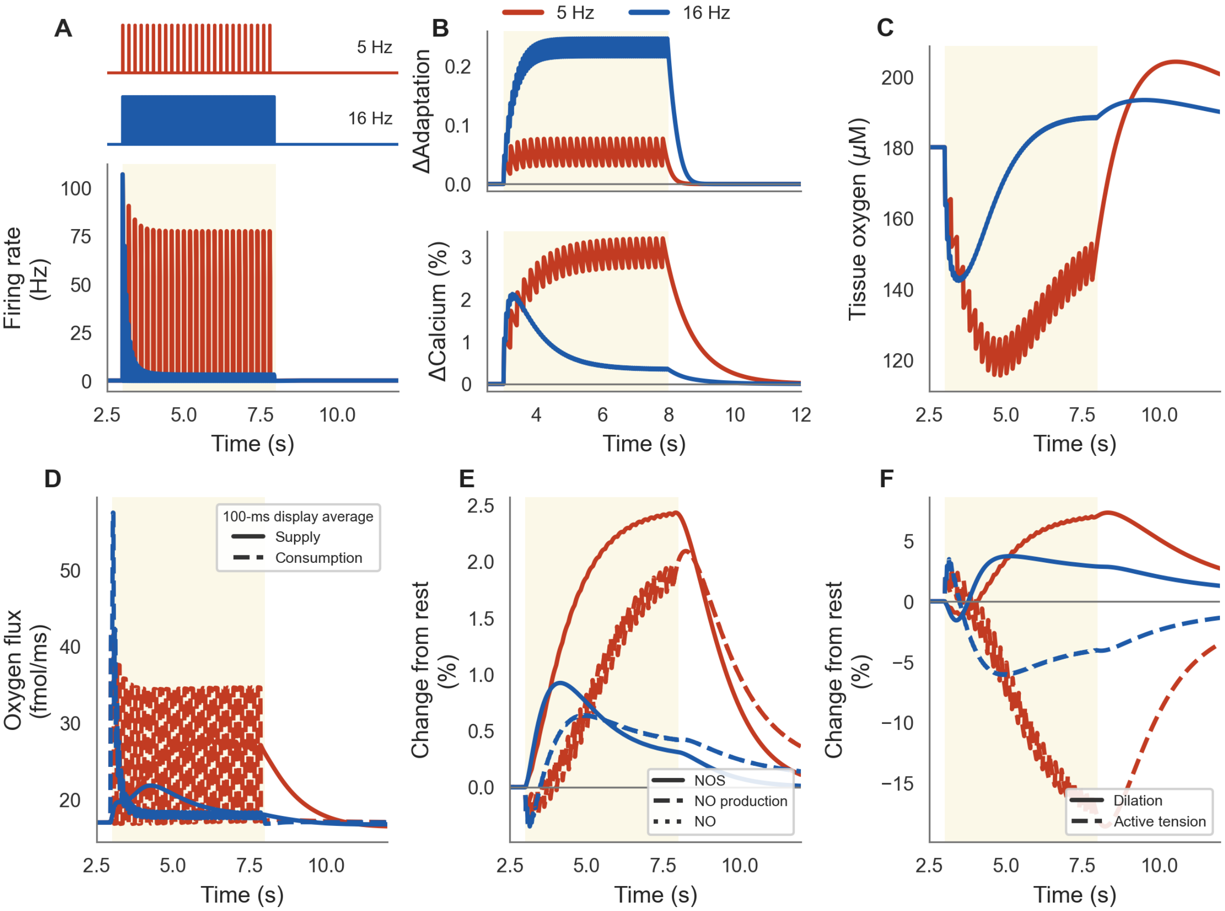



**Figure S5. Model responses to 5- and 16-Hz stimulation.** Representative 5-s simulations follow the pathway from **A**, input and firing rate, through **B**, adaptation and effective calcium, **C**, tissue oxygen, **D**, oxygen supply and consumption, **E**, effective NOS activity, NO production, and NO, to **F**, active wall tension and dilation. Red denotes 5 Hz and blue denotes 16 Hz. In panels with more than one variable, line styles are identified within the panel. The 16-Hz train produces stronger adaptation and weaker sustained biochemical activation, with smaller dilation despite higher tissue oxygen than at 5 Hz.

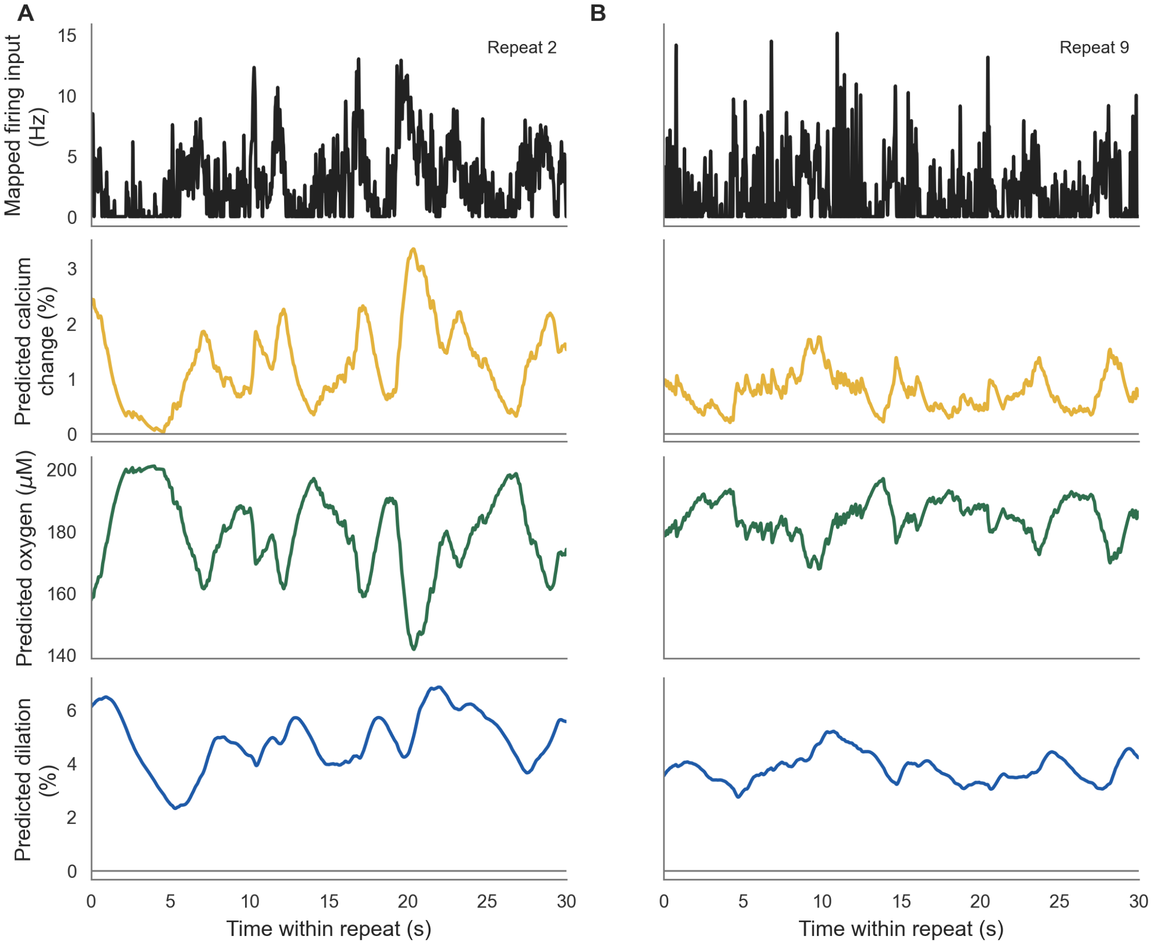


**Figure S6. Predicted vascular responses to individual movie repeats. A,B**, Unaveraged repeats 2 and 9 from the first natural-movie block, illustrating an early and a late response within the block. Each column follows the baseline-adjusted firing input through predicted calcium, tissue oxygen, and arteriolar dilation. The predicted responses vary more slowly than the firing input. Only firing is derived from the recording; all other traces are predictions.

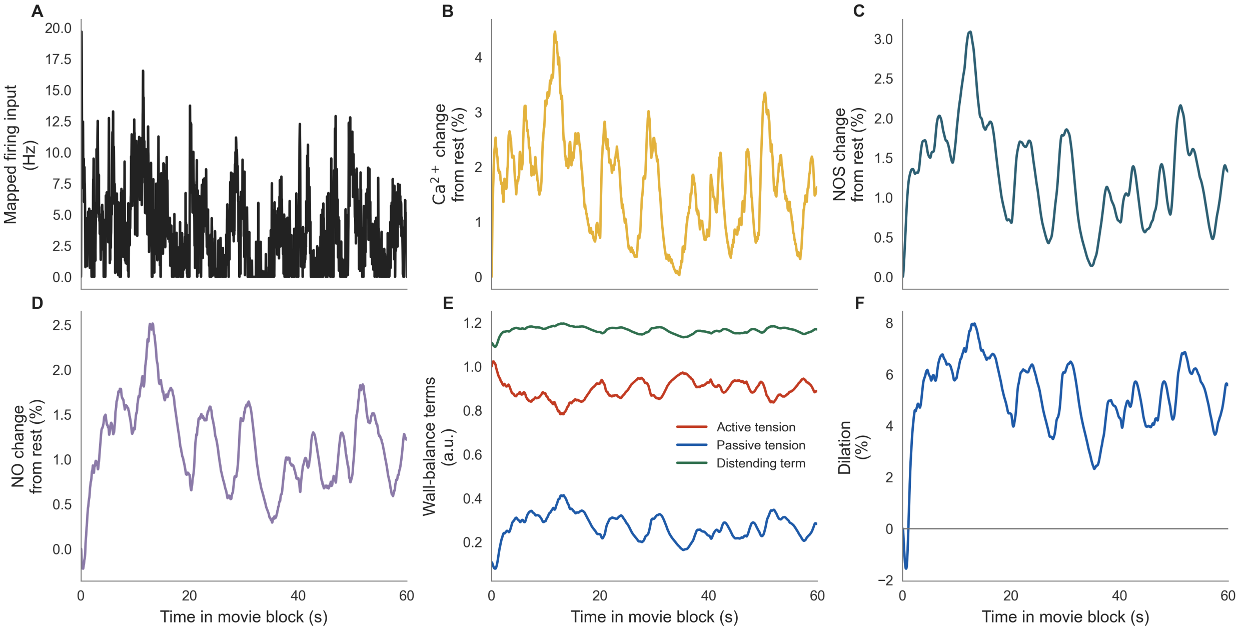


**Figure S7. Model dynamics driven by recorded neuronal activity.** The first 60 s are the same continuous replay shown in main-text Fig. 5A–C. **A**, Baseline-adjusted and clipped firing input. **B–D**, Changes from rest in effective calcium, NOS, and NO. **E**, Active smooth-muscle tension, passive restoring tension, and the distending term in the same units. **F**, Predicted arteriolar dilation. The sequence shows progressive smoothing as the mapped firing input passes through calcium, NOS/NO signaling, and wall mechanics. All signals downstream of firing are model predictions rather than simultaneous experimental measurements.

### References


[1] Ehsan Kheradpezhouh, Mehdi Adibi, and Ehsan Arabzadeh. Response dynamics of rat barrel cortex neurons to repeated sensory stimulation. *Scientific Reports*, 7(1):11445, September 2017. ISSN 2045-2322. doi: 10.1038/s41598-017-11477-6. URL https://www.nature.com/articles/s41598-017-11477-6.

[2] Kou Uchida, Michael P. Reilly, and Toshio Asakura. Molecular Stability and Function of Mouse Hemoglobins. *Zoological Science*, 15(5):703–706, 1998. doi: 10.2108/zsj.15.703. URL https://doi.org/10.2108/zsj.15.703.

[3] Declan G. Lyons, Alexandre Parpaleix, Morgane Roche, and Serge Charpak. Mapping oxygen concentration in the awake mouse brain. *eLife*, 5:e12024, 2016. doi: 10.7554/eLife.12024. URL https://elifesciences.org/articles/12024.

[4] Brian W. Chow, Vicente Nuñez, Luke Kaplan, Adam J. Granger, Karina Bistrong, Hannah L. Zucker, Payal Kumar, Bernardo L. Sabatini, and Chenghua Gu. Caveolae in CNS arterioles mediate neurovascular coupling. *Nature*, 579(7797):106–110, March 2020. ISSN 0028-0836, 1476-4687. doi: 10.1038/s41586-020-2026-1. URL https://www.nature.com/articles/s41586-020-2026-1.

[5] Joshua H. Siegle, Xiaoxuan Jia, Séverine Durand, Sam Gale, Corbett Bennett, Nile Graddis, Greggory Heller, Tamina K. Ramirez, Hannah Choi, Jennifer A. Luviano, Peter A. Groblewski, Ruweida Ahmed, Anton Arkhipov, Amy Bernard, Yazan N. Billeh, Dillan Brown, Michael A. Buice, et al. Survey of spiking in the mouse visual system reveals functional hierarchy. *Nature*, 592(7852):86–92, 2021. doi: 10.1038/s41586-020-03171-x.

[6] Allen Institute for Brain Science. Visual Coding–Neuropixels. AllenSDK documentation, n.d. URL https://allensdk.readthedocs.io/en/latest/visual_coding_neuropixels.html. Accessed November 5, 2026.
